# Diabetes-Associated Immune Proteomic Signatures among Ghanaian, African American, and European American men

**DOI:** 10.64898/2026.12.07.771935

**Authors:** Ezekiel J Wamble, Tsion Zewdu Minas, Tiffany H Dorsey, Yao Tetty, Richard B Biritwum, Andrew A Adjei, James E Mensah, Robert N Hoover, Rick Kittles, Isra Elhussin, Deepa Bedi, Samuel Mwakisha Mwamburi, Ann W. Hsing, Sonja Berndt, Michael B. Cook, Kevin S. Kimbro, Stefan Ambs, Clayton Yates

## Abstract

**Background:** Type 2 diabetes (T2D) involves chronic inflammation and immune dysregulation, yet variation in immune profiles by ancestry and geographic environment remains incompletely understood. We compared immune proteins and inflammation among Ghanaian, African American (AA), and European American (EA) men with and without T2D and examined whether inflammation modified mortality.

**Methods:** We analyzed 1,474 men from the NCI-Ghana and NCI-Maryland cohorts: 647 Ghanaians, 373 AAs, and 454 EAs. Eighty-two immune proteins were measured using Olink proximity extension assays. Associations with T2D were evaluated using multivariable regression adjusted for age, body mass index, and smoking, and a 32-protein inflammation score was used to evaluate mortality using Cox models.

**Results:** T2D prevalence was 30% among AA, 17% among EA, and 7% among Ghanaian men. MMP7 was the only protein associated with T2D across all populations. ADGRG1 was associated with T2D among AA and EA men, whereas PGF, PD-L1, CX3CL1, and NCR1 were elevated only among Ghanaian and AA men with T2D. Systemic inflammation was elevated only among AA men with T2D (q=0.0011). T2D was associated with all-cause mortality (adjusted HR=1.73, 95% CI 1.32–2.26). Men with T2D and high inflammation had the greatest mortality risk (adjusted HR=3.25, 95% CI 2.17–4.87), followed by men with T2D and low inflammation (adjusted HR=1.68, 95% CI 1.06–2.67), versus non-diabetic men with low inflammation. Additive interaction analyses suggested that 34% of excess mortality risk overall and 41% among AA men were attributable to combined T2D and elevated inflammation.

**Conclusions:** Diabetes-associated immune profiles differed by ancestry and geographic environment. Elevated inflammation identified diabetic men at high mortality risk, supporting inflammation as a modifier of T2D outcomes.

## INTRODUCTION

Diabetes has emerged as one of the most pressing global health challenges. Among its various forms, type 2 diabetes (T2D) is the most prevalent, accounting for approximately 95% of all diabetes cases [1]. T2D is a heterogeneous immuno-metabolic disorder characterized by complex interactions among insulin resistance, progressive β-cell dysfunction, impaired glucose homeostasis, and chronic low-grade inflammation, ultimately leading to persistent hyperglycemia and increased risk of complications [2–4].

The development of T2D is influenced by complex interactions among genetic susceptibility, ancestry, and environmental exposures rather than any single factor [5–7]. Genome-wide association studies have identified hundreds of genetic loci associated with T2D susceptibility, many of which regulate β-cell function, insulin secretion, and insulin sensitivity [6, 8]. However, these variants explain only a portion of disease risk, and their distribution and effects differ across ancestral populations. Environmental and geographic factors including dietary patterns, obesity, physical inactivity, urbanization, socio-economic conditions, healthcare access, and environmental exposure substantially modify genetic susceptibility and contribute to marked differences in diabetes prevalence worldwide [9, 10]. Evidence from migration studies further demonstrates that diabetes incidence changes rapidly following relocation to new environments, emphasizing the importance of gene-environment interactions in disease development [11, 12]. Collectively, current evidence supports a multifactorial model in which genetic predisposition interacts with ancestry and environmental context to shape diabetes susceptibility and contribute to population disparities.

Although multiple factors contribute to T2D development, immune dysregulation is increasingly recognized as major driver of disease risk, progression, and complications. There is strong evidence that chronic inflammation precedes T2D [13, 14]. Both innate and adaptive immune dysregulation is central to T2D pathogenesis [14–16]. As the disease progresses, chronic hyperglycemia further amplifies inflammatory signaling and immune dysfunction, creating a self-perpetuating cycle that accelerates metabolic deterioration and disease progression [14, 15]. Inflammation also serves as a critical pathogenic mechanism linking hyperglycemia to end-organ damage and diabetes-related complications [15, 17]. Supporting a causal role for inflammation, therapeutic agents targeting inflammatory pathways have been shown to improve glycemic control and preserve β-cell function, suggesting that inflammation is not merely an associated feature of T2D but a key mechanistic driver of disease progression [15].

The burden of T2D and its complications is disproportionately high among African American (AA) populations, making diabetes a major health disparities concern [18, 19]. Compared to European Americans (EA), AA experience higher rates of diabetic associated complications such as lower extremity amputation, retinopathy, chronic kidney disease, and macular edema [20–23]. These disparities are driven in large part by social and structural determinants of health, including access to healthcare, housing stability, socioeconomic status, chronic stress, structural and institutional racism, and medical mistrust [18, 19, 24]. At the same time, emerging evidence suggests that biological factors associated with ancestry may also contribute to differences in metabolic and inflammatory responses, potentially influencing disease progression and complication risk [25]. Furthermore, studies have shown that populations differing in ancestry and geographic environment exhibit distinct circulating immune and inflammatory profiles, although the extent to which these differences contribute to heterogeneity in T2D remains poorly understood.

To address this knowledge gap, we investigated systemic immune-related proteomic profiles in Ghanaian, AA, and EA men with and without T2D using two well-characterized cohorts. AA represent a population with a high burden of diabetes and diabetes-related complications, whereas indigenous Ghanaians provide an opportunity to examine individuals with shared African ancestry living in a markedly different environmental and socioeconomic context. Consistent with the known epidemiology, AA men had the highest prevalence of diabetes compared with Ghanaian and EA men. MMP7, a matrix remodeling protein linked to inflammation, was associated with diabetes across all populations. In contrast, ADGRG1 (GPR56) was associated with diabetes only among American men, whereas PGF, PD-L1, CX3CL1, and NCR1 were associated exclusively with men of African ancestry. AA men with diabetes also exhibited the highest levels of systemic inflammation. Furthermore, systemic inflammation modified the association between diabetes and all-cause mortality. Compared with non-diabetic men with low systemic inflammation, mortality risk was 68% higher in diabetic men with low inflammation and more than threefold higher in those with high inflammation. Together, these findings demonstrate that immune signatures associated with T2D differ by ancestry and geographic context and identify systemic inflammation as an important modifier of diabetes-associated mortality.

## MATERIALS AND METHODS

### Study Participants

Participants included in this analysis were derived from previously published population-based cohorts originally established to investigate ancestry related immune biology and prostate cancer risk [26–28]; see also previously published cohort description). The present study represents a secondary analysis restricted exclusively to control participants without prostate cancer in order to evaluate associations between ancestry, geographic environment, and systemic immune signatures related to diabetes independent of malignancy associated immune alterations. Participants from the NCI-Maryland cohort were recruited between 2005 and 2015 from the Baltimore Veterans Affairs Medical Center and the University of Maryland Medical Center, with additional control participants recruited through the Maryland Department of Motor Vehicles Administration database. Self-reported race/ethnicity was categorized as AA or EA. Participants from the NCI-Ghana cohort were recruited between 2004 and 2006 using probability sampling based on the Ghana Population and Housing Census and through Korle Bu Teaching Hospital in Accra, Ghana, with self-reported race/ethnicity categorized as Ghanaian (African ancestry). Institutional Review Board approval was obtained from the National Cancer Institute, University of Maryland, University of Ghana, and Johns Hopkins School of Medicine. All participants provided written informed consent. Sample collection, processing, and storage procedures were performed as previously described in the parent cohort publications [26–28]. Diabetes status was self-reported in both cohorts. To assess the likelihood of type 1 diabetes, we examined age at diabetes diagnosis and found that only approximately 1% of participants in the NCI-MD cohort and none in the NCI-Ghana cohort reported a diagnosis before age 20 years, suggesting that the vast majority of diabetes cases were likely type 2 diabetes.

### Measurement of circulating immune-related proteins

Circulating immune-related proteins were quantified in serum using Olink Proteomics multiplex proximity extension assays. Normalized Protein eXpression (NPX) values were generated using Olink’s standard normalization procedures, including intensity normalization. To minimize potential batch effects, all samples were randomly distributed across assay plates and processed in random order. In addition to the platform’s built-in quality controls, 5% blinded duplicate samples were randomly selected and included throughout the study alongside the original specimens. Because samples were randomized across plates, a global median normalization approach was applied to center protein measurements for each assay across all plates. The average intra-plate and inter-plate coefficients of variation were 1.7% and 2.6%, respectively, based on blinded duplicate samples. Ninety-five percent of the samples passed a stringent quality control with coefficients of variation among duplicates at <10% for every marker. Of the 92 proteins measured, 61 had abundance levels above the lower limit of detection (LLOD) in 100% of the samples tested [29]. Because 10 out of the 92 serum proteins were detected (i.e., had levels above LLOD) in <20% of the samples, only the remaining 82 proteins were included in our analysis. Collectively, these quality control procedures yielded highly reproducible protein measurements with minimal technical variation, representing a key strength of the study and enhancing the reliability of downstream association analyses.

### Systemic inflammation score

A composite inflammation score was constructed to capture overall variation across multiple circulating proteins involved in inflammatory pathways. Following previously published approaches [27, 30], the score was calculated as the mean of standardized (z-score transformed) protein concentrations for 32 inflammatory markers: IL6, IL8, IL10, IL12, IL18, CX3CL1, CXCL1, CXCL5, CXCL9, CXCL10, CXCL11, CXCL13, MCP1, MCP2, MCP3, MCP4, CCL3, CCL17, CCL19, CCL20, CCL23, CD40L, TIE2, ADA, Gal9, CD40, LAP-TGFβ1, CD28, HGF, HO1, TNFRSF4, and CSF1. Higher scores indicate a greater overall inflammatory burden. For comparisons between men with and without diabetes, the inflammation score was analyzed as a continuous variable. For survival and interaction analyses, the score was categorized as low (≤ median) or high (> median) using the median value derived from the combined distribution of participants in the NCI-Maryland and NCI-Ghana cohorts. This approach allowed us to evaluate the joint effects of diabetes and overall systemic inflammation on survival outcomes while maintaining adequate statistical power.

### Logistic regression

To examine the association between circulating immune related proteins and diabetes, protein concentrations were categorized into low, intermediate, and high quantiles based on their distribution in each study population (NCI-Ghana and NCI-Maryland study), with the lowest quantile serving as the reference group. Odds ratios (ORs) and 95% confidence intervals (CIs) were estimated using unconditional logistic regression. All models were adjusted for age (years), body mass index (BMI, kg/m-2) at enrollment, and smoking status (never, past, vs. current) to account for potential confounding by demographic, lifestyle, and metabolic factors.

### Survival analysis

Information on patient survival was only obtainable for the NCI-Maryland study. Survival data was obtained from the National Death Index database. We calculated survival for cases from date of study entry to either date of death or to the censor date of December 15, 2022. We built a multivariable Cox regression model with adjustment for other covariables to estimate adjusted HRs and 95% CIs for all-cause mortality. We adjusted for the age (years) and BMI (kg/m-2) at study entry.

### Interaction Analysis

To determine whether systemic inflammation modified the association between diabetes and all-cause mortality, we assessed interaction on both the multiplicative and additive scales using Cox proportional hazards regression models. Multiplicative interaction was evaluated by including a diabetes × inflammation interaction term and testing its significance using a Wald test. Additive interaction was assessed using the relative excess risk due to interaction (RERI), attributable proportion due to interaction (AP), and synergy index (S), which were estimated from hazard ratios derived from the Cox models. Analyses were conducted in both unadjusted and multivariable-adjusted models controlling for age at enrollment, body mass index (BMI), and smoking status, and were repeated in the overall population and stratified by race/ethnicity. Two-sided *P* values <0.05 were considered statistically significant.

### Statistical methods

Statistical analyses were performed using Stata/BE 18.5 and RStudio (version 2024.04.2). Differences in circulating protein levels between diabetic and non-diabetic participants were evaluated using unpaired Student t tests and covariate adjusted linear regression models. Pairwise Pearson correlation analyses were used to assess relationships among immune markers. Logistic regression statistical significance was defined as *P* < 0.05 or false discovery rate adjusted *q* < 0.05 where appropriate to account for multiple testing.

## RESULTS

### AA men had the highest prevalence of diabetes

To investigate the association of immunological factors with diabetes, we utilized two studies with large representations of men of African ancestry: the NCI-Ghana and NCI-Maryland Studies that included 647 Ghanaian, 373 AA, and 454 EA men. Among the three population groups, AA men had the highest prevalence of diabetes (30%) compared to either EA men (17%) or Ghanaian men (7%).

Diabetic AA and EA men were slightly older than their non-diabetic counterparts (AA: 66 vs. 63; EA: 68 vs. 67), whereas Ghanaian men with diabetes were of similar age (mean age: 60) (**Supplementary Table 1**). Diabetic men had a higher BMI compared to non-diabetic men (Ghanaian: 25 vs. 24, AA: 31 vs. 29, EA: 31 vs. 27) (**Supplementary Table 1**). Furthermore, the prevalence of current smokers was higher in non-diabetic Ghanaian (16%) and AA (20%) men compared to their diabetic counterpart (Ghanaian: 5%, AA: 17%). However, for EA men the prevalence of current smokers was higher in diabetic men (13%) than non-diabetic men (9%) (**Supplementary Table 1**).

### Diabetes-associated immune proteins differ by ancestry and geographic location

To assess how diabetic associated immunological factors differ by ancestry and geographic location/ environment, we evaluated differential abundance of 82 immune-related circulating proteins in diabetic vs. non-diabetic men from three population groups: Ghanaian, AA, and EA men. Ghanaians provide an opportunity to examine individuals with shared African ancestry as AA men, while living in a markedly different environmental and socioeconomic context. In Ghanaian men, we identified matrix metalloproteinase-7 (MMP7), Placental growth factor (PGF), programmed death ligand-1 (PD-L1), fractalkine (CX3CL1), and natural cytotoxicity triggering receptor-1 (NCR1) significantly elevated in diabetic patients as compared to non-diabetic patients in an FDR-adjusted analysis (**Fig. 1a and Supplementary Table 2**). Interestingly, PGF, CX3CL1, NCR1, and PDL1 were upregulated in both Ghanaian and AA diabetic men but not in diabetic EA men, suggesting that these may be African ancestry related associations (**Fig. 1b, 2a and 2c, and Supplementary Table 2-3**). We identified only three diabetes-associated proteins, KLRD1, NOS3, and HO1, that were specific to EA men following FDR-adjustment (**Fig. 1c and 2a, Supplementary Table 2**).

**Figure 1.**
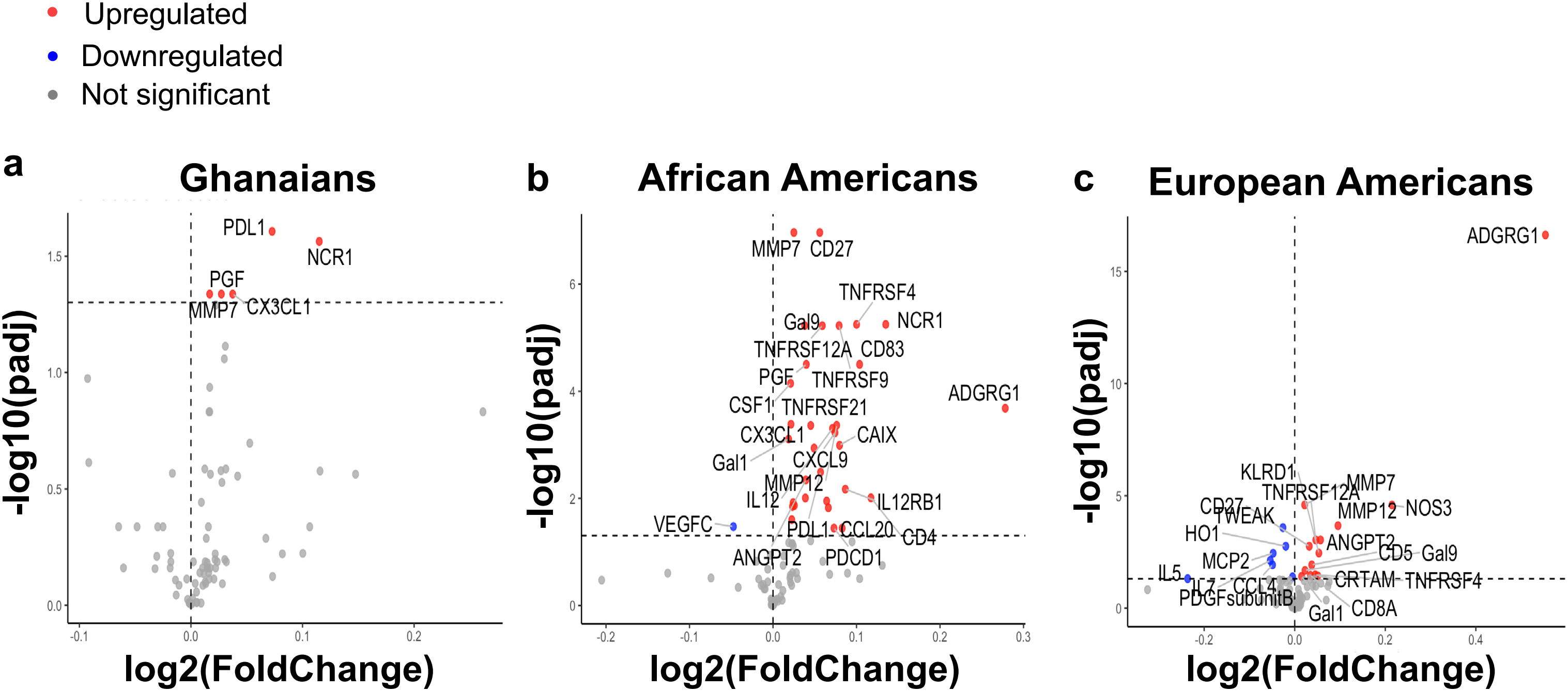
Differential abundance of immune-related circulating proteins by diabetic status. Volcano plots show differences in the levels of 82 immune-related proteins between non-diabetic and diabetic groups in **(a)** Ghanaian [non-diabetic (n=602) vs. diabetic (n=45)], **(b)** AA [non-diabetic (n=259) vs. diabetic (n=114)], and **(c)** EA men [non-diabetic (n=377) vs. diabetic (n=77)].

**Figure 2.**
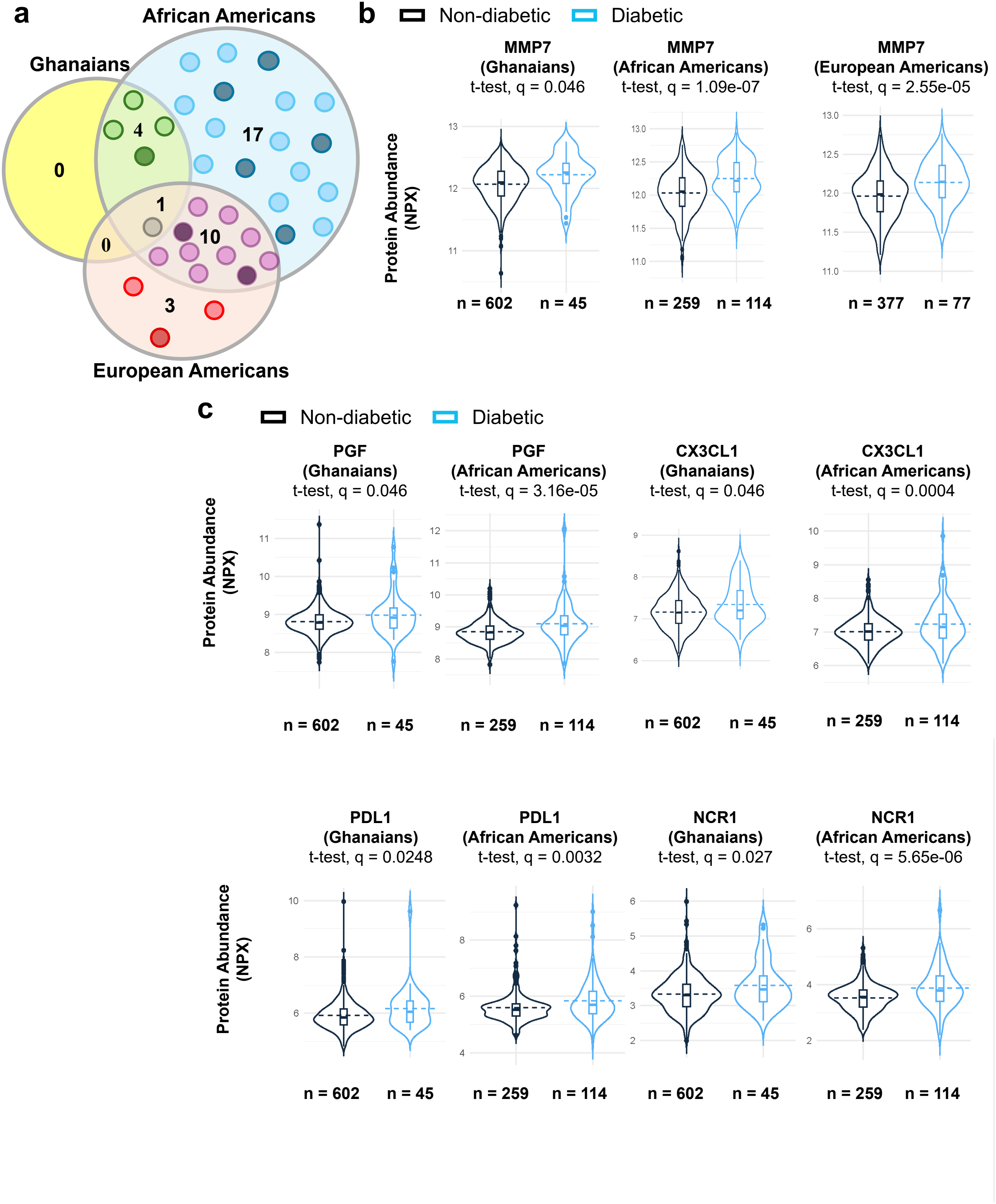
Shared and population-specific diabetes-associated immune-related circulating proteins across Ghanaian, AA, and EA Men. (**a**) Venn diagram showing the number of immune-related circulating proteins significantly associated with diabetes across Ghanaian, AA, and EA men. Each dot represents one protein. (**b**) Violin plots comparing the levels of the common diabetes-associated marker MMP7 between non-diabetic and diabetic Ghanaian, AA, and EA men. (**c**) Violin plots showing four diabetes-associated proteins (PGF, CX3CL1, PDL1, and NCR1) that are upregulated only in diabetic men of African ancestry (Ghanaian and AA). A two-sided t-test was used to compare the levels of the proteins in diabetic vs. non-diabetic men. In (**a-c**), significance was determined at *q* < 0.05.

Overall, AA men exhibited a greater number of diabetes-related differentially abundant proteins than the other population groups, although this may partially reflect the greater statistical power afforded by the greater diabetes prevalence in this group. Specifically, 32 proteins were significantly elevated in AA men with diabetes relative to their non-diabetic counterparts, whereas only 14 proteins showed significant elevation in EA men and 5 proteins for Ghanaian men with diabetes (**Fig. 1 and 2, Supplementary Table 2**). Interestingly, 10 of the 14 diabetes-associated proteins identified in EA men were also elevated in AA men with diabetes, but not in diabetic Ghanaian men, suggesting that these associations may reflect shared U.S.-specific environmental or lifestyle exposures rather than genetic ancestry. These proteins included ADGRG1, CD27, MMP12, Gal1, CD8A, Gal9, TNFRSF12A, CD5, ANGPT2, and TNFRSF4 **(Supplementary Fig. 1–2 and Supplementary Table 4**). Among these, ADGRG1 was the most upregulated protein (**Fig. 1b-c**, **Supplementary Fig. 1 and Supplementary Table 4**). Differences in diabetes treatment patterns, including the use and availability of antidiabetic medications across populations, may also have contributed to the observed proteomic differences.

### MMP7 is consistently associated with diabetes across all three populations

Out of the 82 immune-related proteins evaluated, MMP7 was the only protein significantly elevated in circulation among Ghanian, AA, and EA men with diabetes than their non-diabetic counterpart, even after adjusting for multiple testing (**Fig. 1 and 2, Supplementary Table 2**). This finding suggests that MMP7 has a key role in diabetes regardless of ancestry or geographic origin. To further corroborate the significance of MMP7 with the odds of diabetes, we grouped the levels into tertiles (low, intermediate, and high MMP7 levels) and performed logistic regression analysis. Ghanaian men in the highest tertile of circulating MMP7 levels were 3.5 times more likely to be diabetic (OR 3.52, 95% CI 1.59–9.04) compared to men in the lowest tertile, even after adjusting for age and BMI (**Fig. 3a and Table 1**). Similarly, AA and EA men with highest tertile of MMP7 in their blood were 2.70 (OR: 2.70, 95% CI 1.40-5.19) and 3.51 (OR: 3.51, 95% CI 1.68–7.36) times more likely to be diabetic, respectively, compared to those with the lowest tertile (**Fig. 3b & c and Table1**). Notably, the association between circulating MMP7 levels and diabetes exhibited a dose-dependent relationship across all three populations, with higher MMP7 concentrations corresponding to progressively greater odds of diabetes (**Table 1**).

**Figure 3.**
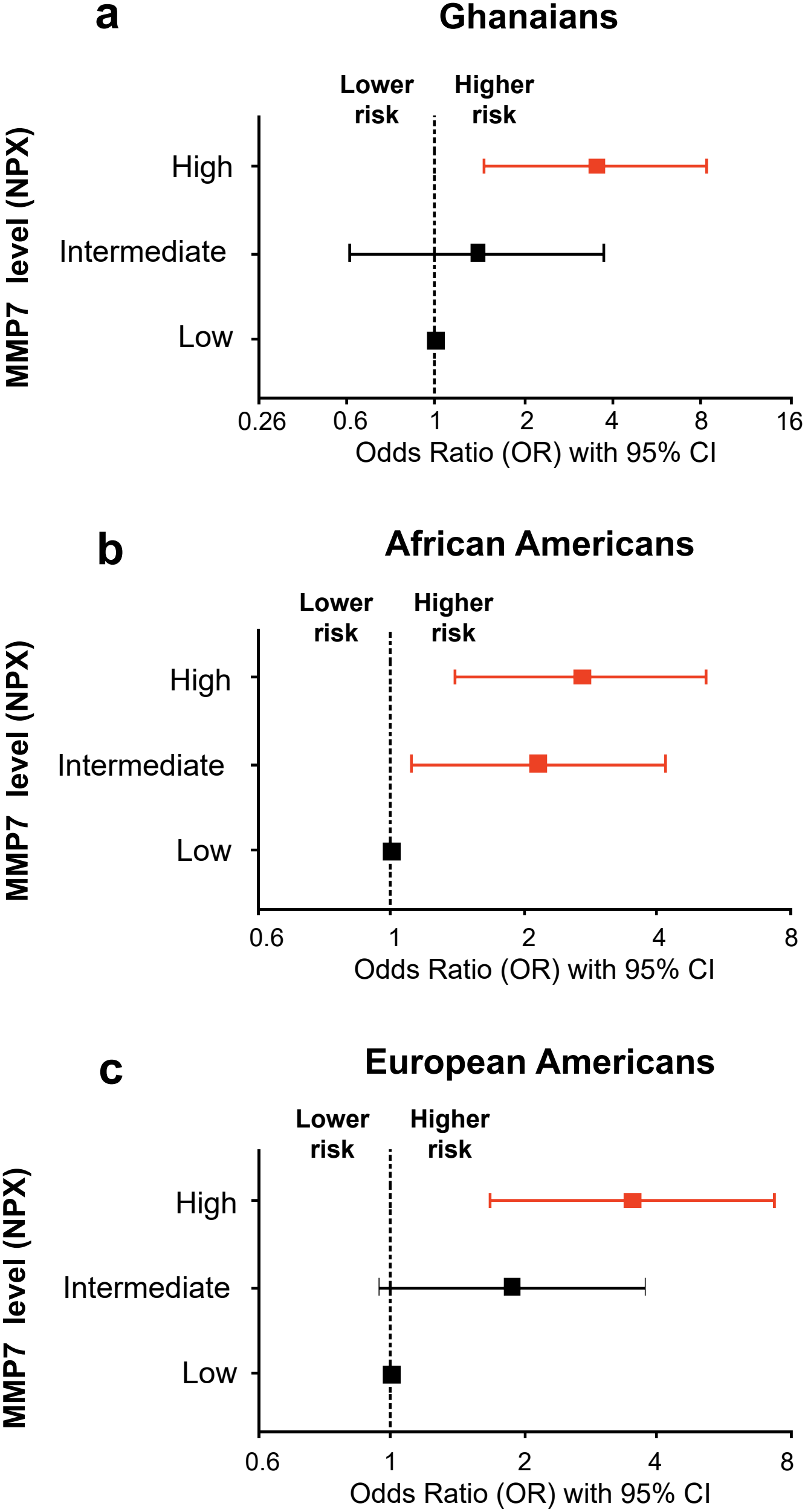
Association of circulating MMP7 levels with diabetes across Ghanaian, AA, and EA men. Logistic regression plots showing the odds of diabetes across circulating MMP7 quantiles, with the lowest quantile serving as the reference group in **(a**) Ghanian (n=647), (b) AA (n=373), and (c) EA (n=454) men. Models were adjusted for age and BMI. Data are presented as odds ratios ± 95% confidence intervals. OR: odds ratio; CI: confidence interval; BMI: Body Mass Index in kg/m^2.

**Table 1.** Association of MMP7 with odds of diabetes case status.

|  | Ghanaian<br>median |  |  |  | African American<br>median |  |  |  | European American<br>median |  |  |  |
|  | Control<br>N | Case<br>N | Univariable<sup>a</sup><br>OR (95% CI) | Multivariable<sup>b</sup><br>OR (95% CI) | Control<br>N | Case<br>N | Univariable<br>OR (95% CI) | Multivariable<br>OR (95% CI) | Control<br>N | Case<br>N | Univariable<br>OR (95% CI) | Multivariable<br>OR (95% CI) |
|---|---|---|---|---|---|---|---|---|---|---|---|---|
| **MMP7** |  |  |  |  |  |  |  |  |  |  |  |  |
| Low | 86 | 14 | Ref. | Ref. | 92 | 17 | Ref. | Ref. | 170 | 19 | Ref. | Ref. |
| Intermediate | 85 | 37 | 1.45 (0.55, 3.83) | 1.39 (0.51, 3.74) | 82 | 39 | 2.57 (1.35, 4.89) | 2.15 (1.11, 4.19) | 132 | 26 | 1.76 (0.94, 3.32) | 1.88 (0.94, 3.78) |
| High | 88 | 63 | 3.34 (1.42, 7.84) | 3.52 (1.47, 8.41) | 85 | 58 | 3.69 (1.99, 6.84) | 2.70 (1.40, 5.19) | 75 | 32 | 3.82 (2.03, 7.16) | 3.51 (1.68, 7.36) |
| *P<sub>trend</sub>* |  |  | 0.0047 | 0.0104 |  |  | 0.0001 | <0.0001 |  |  | 0.0001 | <0.0001 |

<sup>a</sup>Un-adjusted logistic regression analysis
<sup>b</sup>Logistic regression analysis adjusted for age and BMI at recruitment.
*P<sub>trend</sub>* ≤ 0.05 indicate significant associations in the univariable and multivariable logistic regression analysis

### ADGRG1 demonstrates population-specific heterogeneity in its association with diabetes

Adhesion G protein coupled receptor G1 (ADGRG1 or GPR56) was the most differentially upregulated protein in both AA and EA men with diabetes compared to their non-diabetic counterpart (**Fig. 1b and c, Supplementary Fig. 1, Supplementary Table 2**). Interestingly, this protein was not significantly upregulated in Ghanian men with diabetes (**Fig 1a, Supplementary Fig.1, Supplementary Table 2**). The diabetes-associated increase in ADGRG1 was greatest among EA men (β = 1.09), intermediate among AA men (β = 0.51), and smallest among Ghanaian men (β = 0.17). Linear regression analysis demonstrated a significant diabetes-by-population interaction for ADGRG1 serum level (overall *P*-interaction = 4×10^-6). Compared with AA men, the diabetes effect was significantly greater in EA men (interaction β = 0.58, P < 0.001), whereas the difference between Ghanaian and AA men was borderline significant (interaction β = −0.35, P = 0.062). The diabetes-associated increase in ADGRG1 was also significantly greater in EA than Ghanaian men (difference in effect β = 0.93; 95% CI, 0.55-1.30; P < 0.0001), supporting population-specific heterogeneity in the association between diabetes and ADGRG1 levels.

Next, we categorized ADGRG1 levels into tertiles (low, intermediate, and high) and used logistic regression to evaluate their association with diabetes. Compared to men with the lowest ADGRG1 tertile, AAs and EA men with highest tertile of ADGRG1 were 3.44 times (OR: 3.44, 95% CI 1.78-6.64) and 5.16 times (OR: 5.16, 95% CI 2.16-12.32) more likely to be diabetic, respectively, even after adjusting for age and BMI (**Fig. 4 & Supplementary Table 4**). The association between circulating ADGRG1 and diabetes was dose-dependent among AA and EA men, but not Ghanaian men (**Supplementary Table 4**).

**Figure 4.**
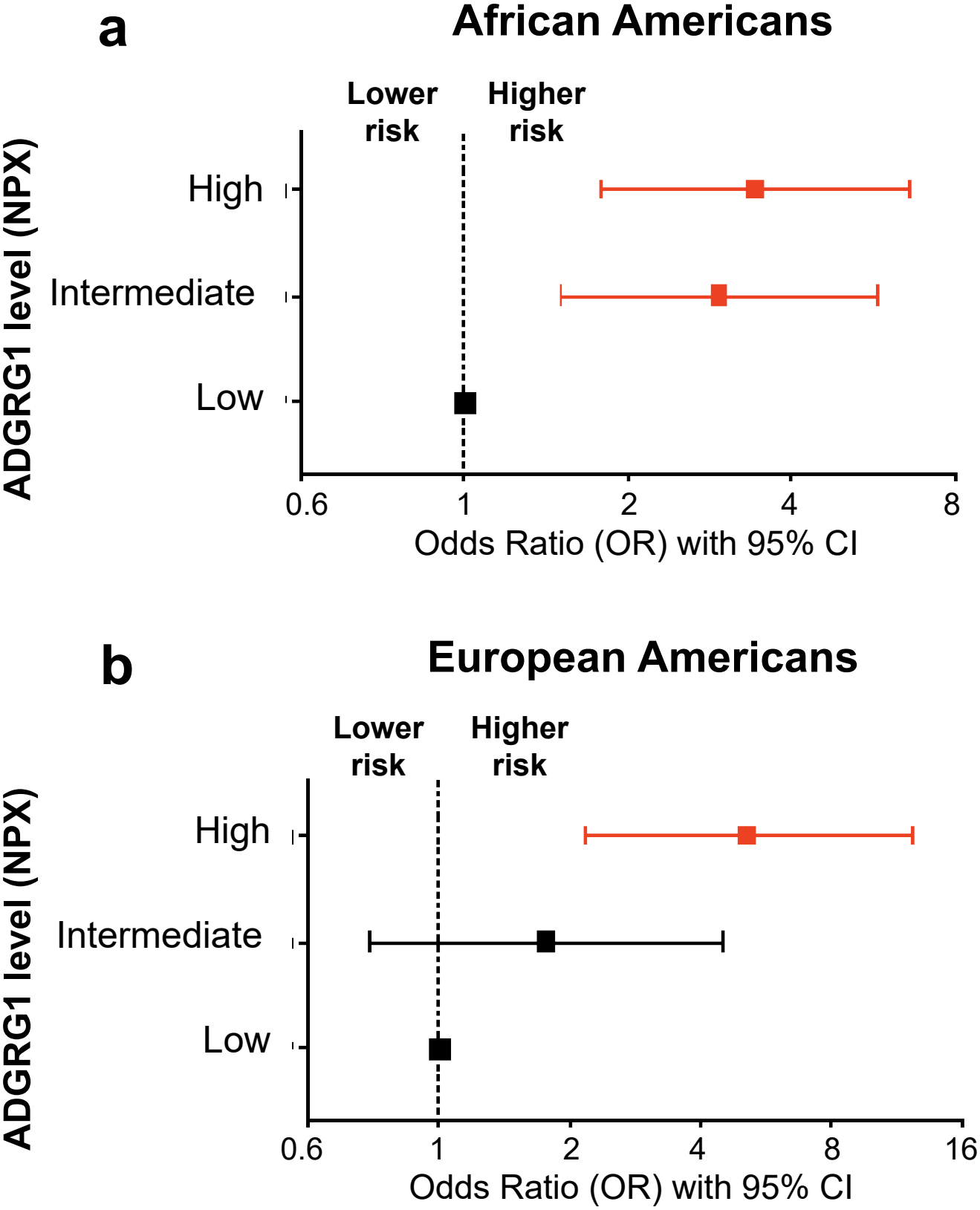
Association of circulating ADGRG1 levels with diabetes among AA and EA men. Logistic regression plots showing the odds of diabetes across circulating ADGRG1 quantiles, with the lowest quantile serving as the reference group in **(a)** AA (n=373), and (**b**) EA (n=454) men. Models were adjusted for age and BMI. Data is presented as odds ratios ± 95% confidence intervals. OR: odds ratio; CI: confidence interval; BMI: Body Mass Index in kg/m^2.

### Systemic inflammation is significantly elevated in AA men with diabetes

Systemic inflammation is associated with the pathogenesis of diabetes [2, 31]. To assess the association of inflammation with diabetes, we generated systemic inflammation score using 32 cytokines (see methods). Next, we compared the inflammation score in diabetic vs. non-diabetic Ghanaian, AA, and EA men. After adjustment for multiple testing, we found that there were no statistically significant differences in the level of systemic inflammation in circulation in diabetic vs. non-diabetic Ghanaian (q-value 0.84) and EA (q-value 0.7) men (**Fig. 5**). However, AA men with diabetes had statistically higher level of systemic inflammation in circulation than their non-diabetic counterpart even after adjusting for multiple testing (q-value 0.0011) (**Fig. 5**).

**Figure 5.**
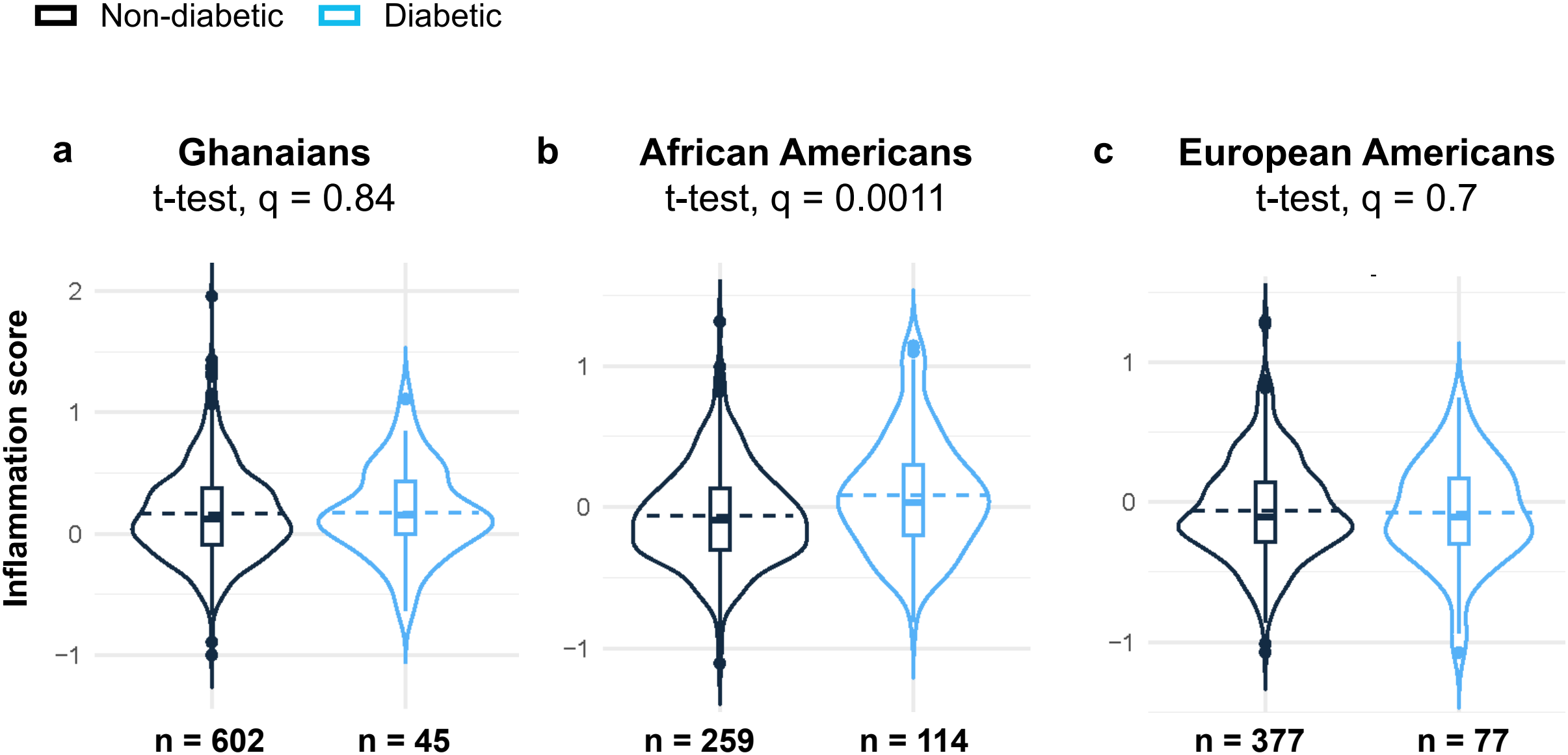
Comparison of systemic inflammation by diabetes status across Ghanaian, AA, and EA men. We compared the level of systemic inflammation, defined by 32 circulating proteins (see methods) in non-diabetic vs. diabetic (**a**) Ghanaian (n= 647), (**b**) AA (n= 373), and (**c**) EA (n= 454) men. An unpaired test was used to compare levels of systemic inflammation between diabetic and non diabetic patients. Significance was determined at *q* < 0.05.

### Coexisting diabetes and elevated systemic inflammation are associated with substantially poorer long-term survival

Because systemic inflammation is a key feature of diabetes and may contribute to adverse clinical outcomes, we evaluated whether inflammation modified the association between diabetes and all-cause mortality over up to 17 years of follow-up. After adjustment for age, body mass index (BMI), and smoking status, diabetic men had a 73% higher risk of death than non-diabetic men (adjusted HR=1.73; 95% CI, 1.32-2.26). To examine the joint effects of diabetes and systemic inflammation, participants were categorized into four groups based on diabetes status and systemic inflammation. Compared with non-diabetic men with low inflammation, diabetic men with low inflammation had a 68% higher risk of mortality (adjusted HR=1.68; 95% CI, 1.06-2.67), whereas diabetic men with high inflammation had a more than threefold higher risk of death (adjusted HR=3.25; 95% CI, 2.17-4.87) (**Fig. 6a**). These findings suggest that elevated inflammation may exacerbate the adverse effects of diabetes on survival. This pattern was observed in both AA and EA men but was more pronounced among AA men. Among AAs, men with both diabetes and high inflammation had more than a fourfold higher risk of death (adjusted HR=4.35; 95% CI, 2.40-7.88), compared with an adjusted HR of 1.93 (95% CI, 0.95-3.91) for diabetic men with low inflammation (**Fig. 6b**). Among EA men, the corresponding adjusted HRs for diabetic men with high vs. low inflammation were 2.51 (95% CI, 1.33-4.75) and 1.72 (95% CI, 0.91-3.26), respectively (**Fig. 6c)**.

**Figure 6.**
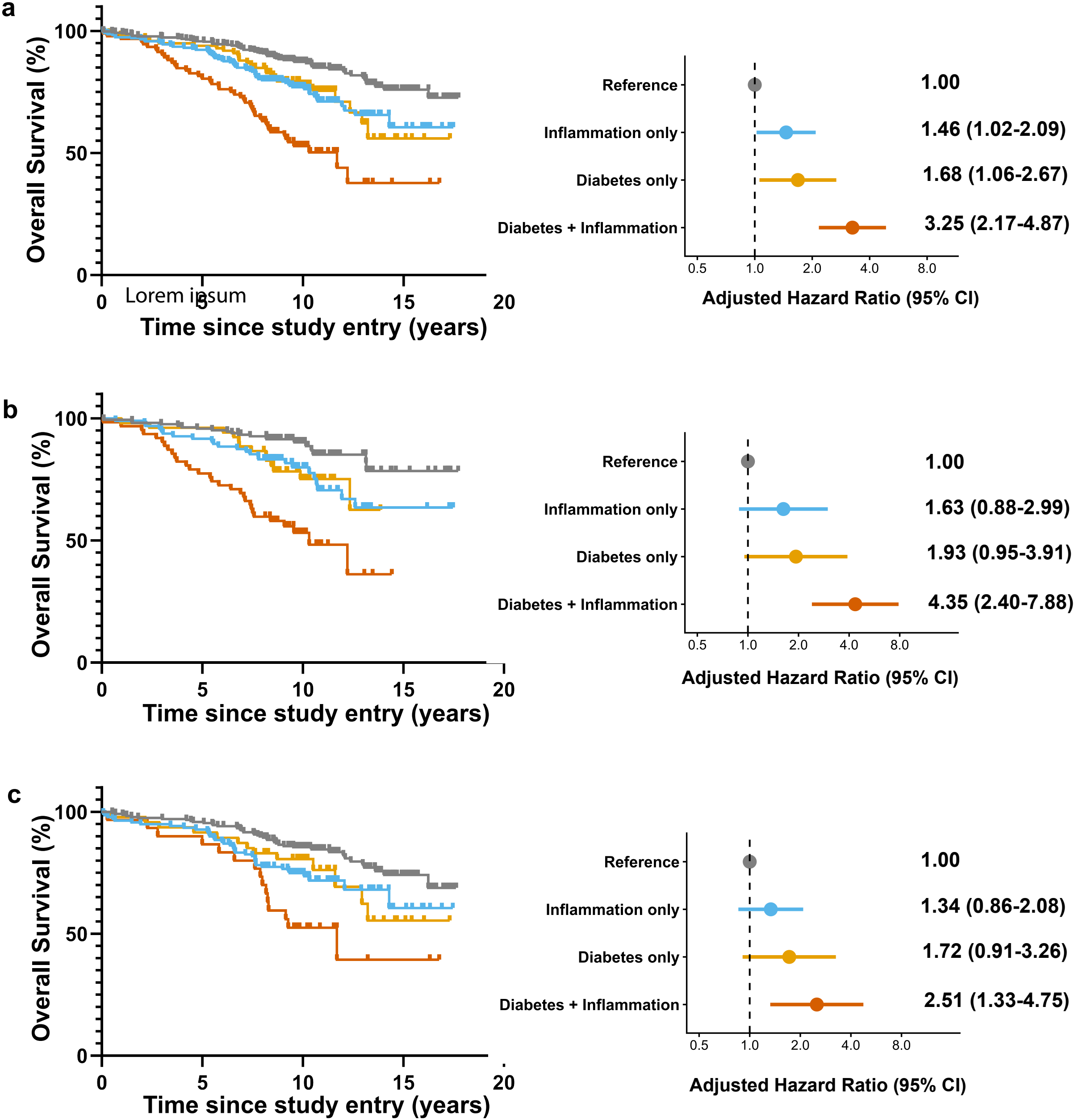
Combined effects of diabetes and systemic inflammation on all-cause mortality. Kaplan-Meier survival curves (left) and adjusted hazard ratios (95% CIs; right) for all-cause mortality according to combined diabetes and inflammation status in the (**a**) overall population, (**b**) AA men, and (**c**) EA men. Gray indicates Reference (no diabetes/low inflammation), blue indicates Inflammation only (no diabetes/high inflammation), orange indicates Diabetes only (diabetes/low inflammation), and red indicates Diabetes + Inflammation (diabetes/high inflammation). Sample sizes for Reference, Inflammation only, Diabetes only, and Diabetes + Inflammation groups were: Overall (402, 234, 99, and 92); African American men (164, 95, 52, and 62); and European American men (238, 139, 47, and 30), respectively. Hazard ratios were adjusted for age, body mass index, and smoking status at study enrollment. The dashed vertical line denotes HR = 1.0.

To formally assess interaction, we evaluated both multiplicative and additive scales. No statistically significant multiplicative interaction was observed in the overall population (adjusted interaction HR=1.32; 95% CI, 0.73-2.41; *P-interaction*=0.362) or within racial/ethnic subgroups. In contrast, additive interaction measures were consistently positive. In the overall population, the adjusted relative excess risk due to interaction (RERI) was 1.11 (95% CI, −0.13 to 2.34), indicating that 34.0% of the excess mortality risk among men with both diabetes and elevated inflammation was attributable to their joint effect [Attributable Proportion (AP)=34.0%; Synergy Index (S)=1.97]. Evidence of additive interaction was strongest among AA men (RERI=1.79; 95% CI, −0.28 to 3.87; AP=41.3%; S=2.15) and weaker among EA men (RERI=0.45; 95% CI, −1.24 to 2.15; AP=18.0%; S=1.44).

Overall, although multiplicative interaction was not statistically significant, additive interaction measures were consistently positive, particularly among AA, where approximately 40% of the excess mortality risk among individuals with both diabetes and elevated inflammation appeared attributable to their combined effects. These findings suggest a potential synergistic relationship between diabetes and inflammation on survival that warrants further investigation in larger studies.

## DISCUSSION

Among the proteins we found to be associated with T2D, MMP7 emerged as one of the most consistent findings across populations. MMP7 is a zinc-dependent matrix metalloproteinase primarily expressed by epithelial cells and involved in extracellular matrix (ECM) remodeling, tissue repair, and cell signaling [32]. Under normal physiological conditions, circulating MMP7 levels are low but increase in response to tissue injury and pathological stress; with injured epithelial tissues, particularly the kidney, believed to be a major source of circulating MMP7 [33, 34]. Although relatively few studies have examined circulating MMP7 in relation to T2D, available evidence consistently demonstrates higher levels in individuals with diabetes than in healthy controls [35, 36]. Elevated MMP7 has also been associated with diabetic kidney disease, albuminuria, cardiac fibrosis, and diastolic dysfunction, [37, 38]. Our findings confirm and extend these observations in large population-based cohorts and demonstrate a remarkably consistent association between circulating MMP7 and T2D among Ghanaian, AA, and EA men. Although the association itself is not novel, its reproducibility across populations differing in ancestry and geographic environment strengthens the evidence that MMP7 is a robust biomarker of diabetes-related pathophysiology. To our knowledge, this is the first study to demonstrate conservation of the MMP7-T2D association across indigenous West Africans and populations of African and European ancestry within a common analytical framework.

The biological basis for this association is well supported. Hyperglycemia is known to upregulate matrix metalloproteinase expression, promoting ECM turnover, vascular remodeling, and fibrotic responses that contribute to diabetes-related tissue injury [36, 39]. In addition, the chronic low-grade inflammatory state characteristic of T2D, including activation of TNF-α, IL-1β, and IL-6 signaling pathways, can further stimulate MMP7 expression [40]. Elevated circulating MMP7 therefore likely reflects ongoing tissue remodeling and injury arising from hyperglycemia and inflammation rather than a primary driver of diabetes development. The reproducibility of this association across populations suggests that these processes represent fundamental features of T2D biology that are largely conserved across ancestry groups.

In contrast to MMP7, which showed a highly conserved association with diabetes, ADGRG1 (GPR56) exhibited substantial population heterogeneity. ADGRG1 was the most strongly upregulated circulating protein associated with diabetes in both AA and EA men, with a dose-dependent increase in the odds of diabetes across ADGRG1 tertiles. This finding extends previous plasma proteomic studies identifying ADGRG1 as a novel diabetes-associated protein [41]. Although the source of circulating ADGRG1 remains uncertain, its biological role supports a link with diabetes-related tissue injury. ADGRG1 is highly expressed in pancreatic islets, where it regulates β-cell survival and function, and its expression is reduced in islets from individuals with type 2 diabetes [42]. In contrast, ADGRG1 expression is increased in glomerular endothelial cells during diabetic kidney disease, where it promotes endothelial dysfunction and renal injury [43], suggesting that elevated circulating ADGRG1 may reflect diabetes-associated vascular and tissue remodeling.

Notably, the association between ADGRG1 and diabetes was strongest among EA men, intermediate among AA men, and absent among Ghanaian men. These differences may reflect variation in diabetes severity, disease duration, cumulative tissue injury, genetic background, or environmental exposures across populations. Together, our findings indicate that while circulating ADGRG1 is a promising biomarker of diabetes, its clinical utility may be population-specific, underscoring the importance of validating emerging protein biomarkers in diverse ancestral populations. Regardless of the underlying mechanism, our findings indicate that while MMP7 appears to capture a conserved aspect of diabetes biology, ADGRG1 may represent a more context-dependent biomarker whose clinical utility varies across populations. These observations underscore the importance of validating emerging protein biomarkers in diverse ancestral groups before widespread application.

Additional evidence for population heterogeneity was observed for PGF, CX3CL1, NCR1, and PD-L1, which were elevated only among Ghanaian and AA men with diabetes. These proteins converge on pathways involved in endothelial activation, leukocyte recruitment, innate immune activation, and immune regulation, suggesting that diabetes among men of African ancestry may be accompanied by a distinct inflammatory-vascular signature. PGF promotes angiogenesis and endothelial activation [44], CX3CL1 regulates monocyte and NK-cell recruitment through CX3CR1 [45], NCR1 reflects NK-cell activation [46], and PD-L1 functions as a key immune checkpoint limiting chronic inflammation [47]. The ancestry-specific associations may reflect differences in the regulation of immune and vascular inflammatory pathways rather than constitutive differences in circulating protein concentrations. Previous studies have demonstrated that genetic ancestry influences immune gene expression and inflammatory responses [48, 49], while large-scale pQTL studies have established that circulating protein levels are strongly regulated by inherited genetic variation [50, 51]. Together, these findings provide biological plausibility for ancestry-dependent associations between immune-related proteins and diabetes.

Chronic low-grade inflammation is widely recognized as a central mechanism linking obesity, insulin resistance, β-cell dysfunction, and vascular injury throughout the course of type 2 diabetes [14]. Consistent with this framework, systemic inflammation was significantly elevated only among AA men with diabetes and identified diabetic individuals at particularly high risk of death. Although multiplicative interaction was not statistically significant, additive interaction measures suggested that inflammation amplified the adverse effect of diabetes on survival, with approximately 40% of the excess mortality risk among AA men with both diabetes and elevated inflammation attributable to their combined effects. These findings extend prospective studies demonstrating that inflammatory biomarkers, including high-sensitivity C-reactive protein and soluble urokinase plasminogen activator receptor (suPAR), predict incident diabetes, diabetes complications, and mortality [52, 53]. Rather than indicating intrinsic biological differences, the inflammatory phenotype observed among AA men likely reflects interactions between inherited susceptibility and environmental or structural exposures. Our previous work demonstrated that neighborhood deprivation was associated with inflammatory immune pathways and that West African genetic ancestry modified these associations [54, 55]. Similarly, neighborhood disadvantage, chronic psychosocial stress, and structural racism are increasingly recognized as upstream determinants of diabetes outcomes through sustained immune activation [56]. The absence of a comparable inflammatory signal among Ghanaian men should be interpreted cautiously given the relatively small number of diabetic participants. Collectively, these findings support the hypothesis that chronic inflammation represents a biological interface through which social and environmental exposures influence diabetes progression and survival.

This study has several limitations. First, diabetes status was based on self-report rather than standardized biochemical measurements such as fasting plasma glucose or glycated hemoglobin (HbA1c), raising the possibility of disease misclassification. However, self-reported physician-diagnosed diabetes has been shown to have high specificity and reasonable validity in epidemiologic studies, although undiagnosed diabetes may have been missed. Second, information on glycemic control, diabetes duration, and antidiabetic medication use was unavailable. Because several glucose-lowering therapies, including metformin, GLP-1 receptor agonists, SGLT2 inhibitors, insulin, and thiazolidinediones, have immunomodulatory and anti-inflammatory effects, we cannot exclude treatment-related influences on circulating protein levels. Third, the relatively small number of diabetic Ghanaian participants limited statistical power to detect modest associations and may partially explain the absence of some population-specific findings. Finally, the cross-sectional design precludes causal inference regarding whether the observed immune alterations contribute to diabetes development or represent downstream consequences of established disease.

In conclusion, this study demonstrates that diabetes-associated immune signatures differ across populations defined by ancestry and geographic environment. Whereas MMP7 appears to represent a conserved biomarker of diabetes across populations, ADGRG1 and several immune-related proteins exhibited marked population heterogeneity. Furthermore, systemic inflammation identified AA men with diabetes at particularly high risk of mortality, highlighting inflammation as a potential biological pathway linking diabetes to adverse clinical outcomes. These findings underscore the importance of including diverse populations in biomarker discovery studies and support future longitudinal investigations integrating proteomics, genomics, and social determinants of health to better understand population differences in diabetes pathophysiology.

## ACKNOWLEDGMENTS

C. Yates was funded by CRUK (NCI-1OT2CA297504 and CGCATG-2023/100022) and NIH/NCI (NCI-U54CA295336). NCI-Maryland Prostate Cancer Case Control Study was funded by the Intramural Research Program of the Center for Cancer Research (ZIA BC010499 and ZIA BC010624, to S. Ambs). We would like to thank personnel at the University of Maryland and the Baltimore Veterans Administration Hospital for their contributions with the recruitment of study participants to the NCI-Maryland Prostate Cancer Case Control Study. We are also deeply grateful to the study participants for their time and commitment, which made this research possible.

## REFERENCES

1. Schwarz, P., IDF global clinical practice recommendations for managing type 2 diabetes - 2025. Diabetes Res Clin Pract, 2025. 222 Suppl 1: p. 112158.

2. Lu, X., et al., Type 2 diabetes mellitus in adults: pathogenesis, prevention and therapy. Signal Transduct Target Ther, 2024. 9(1): p. 262.

3. Tsalamandris, S., et al., The Role of Inflammation in Diabetes: Current Concepts and Future Perspectives. European Cardiology Review, 2019. 14(1): p. 50–59.

4. Datta, D., et al., Pathophysiological hallmarks in type 2 diabetes heterogeneity (review). Diabetol Int, 2025. 16(2): p. 201–222.

5. Chaturvedi, N., et al., Race, ethnicity and ancestry in global diabetes research: grappling with complexity to advance equity and scientific integrity - a narrative review and viewpoint. Diabetologia, 2025. 68(11): p. 2318–2326.

6. DeForest, N. and A.R. Majithia, Genetics of Type 2 Diabetes: Implications from Large-Scale Studies. Curr Diab Rep, 2022. 22(5): p. 227–235.

7. McCarthy, M.I., Painting a new picture of personalised medicine for diabetes. Diabetologia, 2017. 60(5): p. 793–799.

8. Tan, W.X., et al., Prioritization of genes associated with type 2 diabetes mellitus for functional studies. Nat Rev Endocrinol, 2023. 19(8): p. 477–486.

9. Tremblay, J. and P. Hamet, Environmental and genetic contributions to diabetes. Metabolism, 2019. 100S: p. 153952.

10. Chen, L., D.J. Magliano, and P.Z. Zimmet, The worldwide epidemiology of type 2 diabetes mellitus--present and future perspectives. Nat Rev Endocrinol, 2011. 8(4): p. 228–36.

11. Agyemang, C., E.L. van der Linden, and L. Bennet, Type 2 diabetes burden among migrants in Europe: unravelling the causal pathways. Diabetologia, 2021. 64(12): p. 2665–2675.

12. Bennet, L. and C. Agyemang, Prevention of type 2 diabetes in migrant populations from low- and middle-income countries living in high-income countries. Diabetologia, 2025. 68(11): p. 2405–2419.

13. Roden, M. and G.I. Shulman, The integrative biology of type 2 diabetes. Nature, 2019. 576(7785): p. 51–60.

14. Donath, M.Y. and S.E. Shoelson, Type 2 diabetes as an inflammatory disease. Nat Rev Immunol, 2011. 11(2): p. 98–107.

15. Donath, M.Y., C.A. Dinarello, and T. Mandrup-Poulsen, Targeting innate immune mediators in type 1 and type 2 diabetes. Nat Rev Immunol, 2019. 19(12): p. 734–746.

16. SantaCruz-Calvo, S., et al., Adaptive immune cells shape obesity-associated type 2 diabetes mellitus and less prominent comorbidities. Nat Rev Endocrinol, 2022. 18(1): p. 23–42.

17. Forbes, J.M. and M.E. Cooper, Mechanisms of diabetic complications. Physiol Rev, 2013. 93(1): p. 137–88.

18. Diaz-Thomas, A., et al., Tailoring interventions to close gaps in diabetes mellitus care. Nat Rev Endocrinol, 2026. 22(6): p. 356–368.

19. Hill-Briggs, F., et al., Social Determinants of Health, Race, and Diabetes Population Health Improvement: Black/African Americans as a Population Exemplar. Curr Diab Rep, 2022. 22(3): p. 117–128.

20. Goldberg, J.B., et al., The effect of risk and race on lower extremity amputations among Medicare diabetic patients. J Vasc Surg, 2012. 56(6): p. 1663–8.

21. Harris, M.I., et al., Is the risk of diabetic retinopathy greater in non-Hispanic blacks and Mexican Americans than in non-Hispanic whites with type 2 diabetes? A U.S. population study. Diabetes Care, 1998. 21(8): p. 1230–5.

22. Sinha, S.K., et al., Association of race/ethnicity, inflammation, and albuminuria in patients with diabetes and early chronic kidney disease. Diabetes Care, 2014. 37(4): p. 1060–8.

23. Varma, R., et al., Prevalence of and risk factors for diabetic macular edema in the United States. JAMA Ophthalmol, 2014. 132(11): p. 1334–40.

24. Fisher-Hoch, S.P., et al., Undiagnosed Diabetes and Pre-Diabetes in Health Disparities. PLoS One, 2015. 10(7): p. e0133135.

25. Utumatwishima, J.N., et al., Reversing the tide - diagnosis and prevention of T2DM in populations of African descent. Nat Rev Endocrinol, 2018. 14(1): p. 45–56.

26. Cook, M.B., et al., A genome-wide association study of prostate cancer in West African men. Human Genetics, 2014. 133(5): p. 509–521.

27. Minas, T.Z., et al., Serum proteomics links suppression of tumor immunity to ancestry and lethal prostate cancer. Nature Communications, 2022. 13.

28. Minas, T.Z., et al., IFNL4-ΔG is associated with prostate cancer among men at increased risk of sexually transmitted infections. Communications Biology, 2018. 1.

29. Minas, T.Z., et al., Serum proteomics links suppression of tumor immunity to ancestry and lethal prostate cancer. Nat Commun, 2022. 13(1): p. 1759.

30. Pichardo, M.S., et al., Association of Neighborhood Deprivation With Prostate Cancer and Immune Markers in African American and European American Men. JAMA Network Open, 2023. 6(1): p. e2250419–e2250419.

31. Bleriot, C., et al., Inflammatory and immune etiology of type 2 diabetes. Trends Immunol, 2023. 44(2): p. 101–109.

32. Page-McCaw, A., A.J. Ewald, and Z. Werb, Matrix metalloproteinases and the regulation of tissue remodelling. Nat Rev Mol Cell Biol, 2007. 8(3): p. 221–33.

33. Liu, Z., R.J. Tan, and Y. Liu, The Many Faces of Matrix Metalloproteinase-7 in Kidney Diseases. Biomolecules, 2020. 10(6).

34. Parks, W.C., C.L. Wilson, and Y.S. Lopez-Boado, Matrix metalloproteinases as modulators of inflammation and innate immunity. Nat Rev Immunol, 2004. 4(8): p. 617–29.

35. Kadoglou, N.P., et al., The impact of type 2 diabetes and atorvastatin treatment on serum levels of MMP-7 and MMP-8. Exp Clin Endocrinol Diabetes, 2014. 122(1): p. 44–9.

36. Md Moin, A.S., et al., Acute hypoglycemia attenuates serum matrix metalloproteinases and tissue inhibitors of metalloproteinases in type 2 diabetes. Diabetes Res Clin Pract, 2026. 231: p. 113076.

37. Ban, C.R., et al., Serum MMP-7 is increased in diabetic renal disease and diabetic diastolic dysfunction. Diabetes Res Clin Pract, 2010. 87(3): p. 335–41.

38. Hirohama, D., et al., Unbiased Human Kidney Tissue Proteomics Identifies Matrix Metalloproteinase 7 as a Kidney Disease Biomarker. J Am Soc Nephrol, 2023. 34(7): p. 1279–1291.

39. Thrailkill, K.M., R. Clay Bunn, and J.L. Fowlkes, Matrix metalloproteinases: their potential role in the pathogenesis of diabetic nephropathy. Endocrine, 2009. 35(1): p. 1–10.

40. Hayden, D.M., C. Forsyth, and A. Keshavarzian, The role of matrix metalloproteinases in intestinal epithelial wound healing during normal and inflammatory states. J Surg Res, 2011. 168(2): p. 315–24.

41. Gummesson, A., et al., Longitudinal plasma protein profiling of newly diagnosed type 2 diabetes. EBioMedicine, 2021. 63: p. 103147.

42. Duner, P., et al., Adhesion G Protein-Coupled Receptor G1 (ADGRG1/GPR56) and Pancreatic beta-Cell Function. J Clin Endocrinol Metab, 2016. 101(12): p. 4637–4645.

43. Wu, J., et al., GPR56 Promotes Diabetic Kidney Disease Through eNOS Regulation in Glomerular Endothelial Cells. Diabetes, 2023. 72(11): p. 1652–1663.

44. Carmeliet, P. and R.K. Jain, Molecular mechanisms and clinical applications of angiogenesis. Nature, 2011. 473(7347): p. 298–307.

45. Lee, M., et al., Tissue-specific Role of CX(3)CR1 Expressing Immune Cells and Their Relationships with Human Disease. Immune Netw, 2018. 18(1): p. e5.

46. Vivier, E., et al., Innate or adaptive immunity? The example of natural killer cells. Science, 2011. 331(6013): p. 44–9.

47. Francisco, L.M., P.T. Sage, and A.H. Sharpe, The PD-1 pathway in tolerance and autoimmunity. Immunol Rev, 2010. 236: p. 219–42.

48. Nedelec, Y., et al., Genetic Ancestry and Natural Selection Drive Population Differences in Immune Responses to Pathogens. Cell, 2016. 167(3): p. 657–669 e21.

49. Quach, H., et al., Genetic Adaptation and Neandertal Admixture Shaped the Immune System of Human Populations. Cell, 2016. 167(3): p. 643–656 e17.

50. Sun, B.B., et al., Genomic atlas of the human plasma proteome. Nature, 2018. 558(7708): p. 73–79.

51. Ferkingstad, E., et al., Large-scale integration of the plasma proteome with genetics and disease. Nat Genet, 2021. 53(12): p. 1712–1721.

52. Pradhan, A.D., et al., C-reactive protein, interleukin 6, and risk of developing type 2 diabetes mellitus. JAMA, 2001. 286(3): p. 327–34.

53. Hayek, S.S., et al., Predicting Mortality in African Americans With Type 2 Diabetes Mellitus: Soluble Urokinase Plasminogen Activator Receptor, Coronary Artery Calcium, and High-Sensitivity C-Reactive Protein. J Am Heart Assoc, 2018. 7(9).

54. Pichardo, M.S., et al., Association of Neighborhood Deprivation With Prostate Cancer and Immune Markers in African American and European American Men. JAMA Netw Open, 2023. 6(1): p. e2251745.

55. Pichardo, C.M., et al., West African Genetic Ancestry, Neighborhood Deprivation, and Prostate Cancer. JAMA Netw Open, 2024. 7(9): p. e2433546.

56. Hill-Briggs, F., et al., Social Determinants of Health and Diabetes: A Scientific Review. Diabetes Care, 2020. 44(1): p. 258–79.

