## Supplemental Figures for "Diabetes-Associated Immune Proteomic Signatures among Ghanaian, African American, and European American men"

### Supplementary Fig. 1

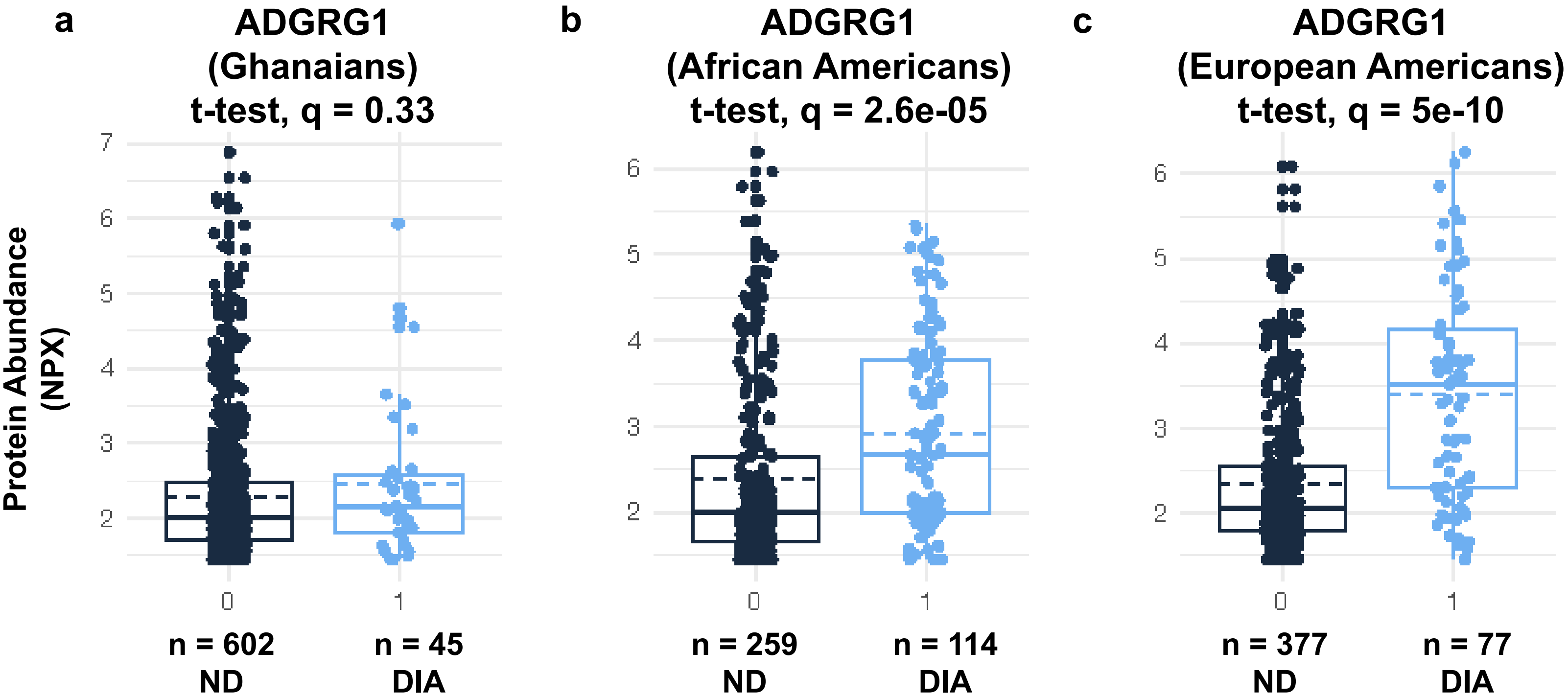


**Supplementary Figure 1.** Box plots comparing the levels of ADGRG1between non-diabetic and diabetic Ghanaian (n=647), AA (n=373), and EA men (n=454). ADGRG1 was the most upregualted protien in the blood of American men with diabetes compared to their non-diabetic counterpart. A two-sided t-test was used to compare the levels of the proteinsSignificance was determined at $q < 0.05$.

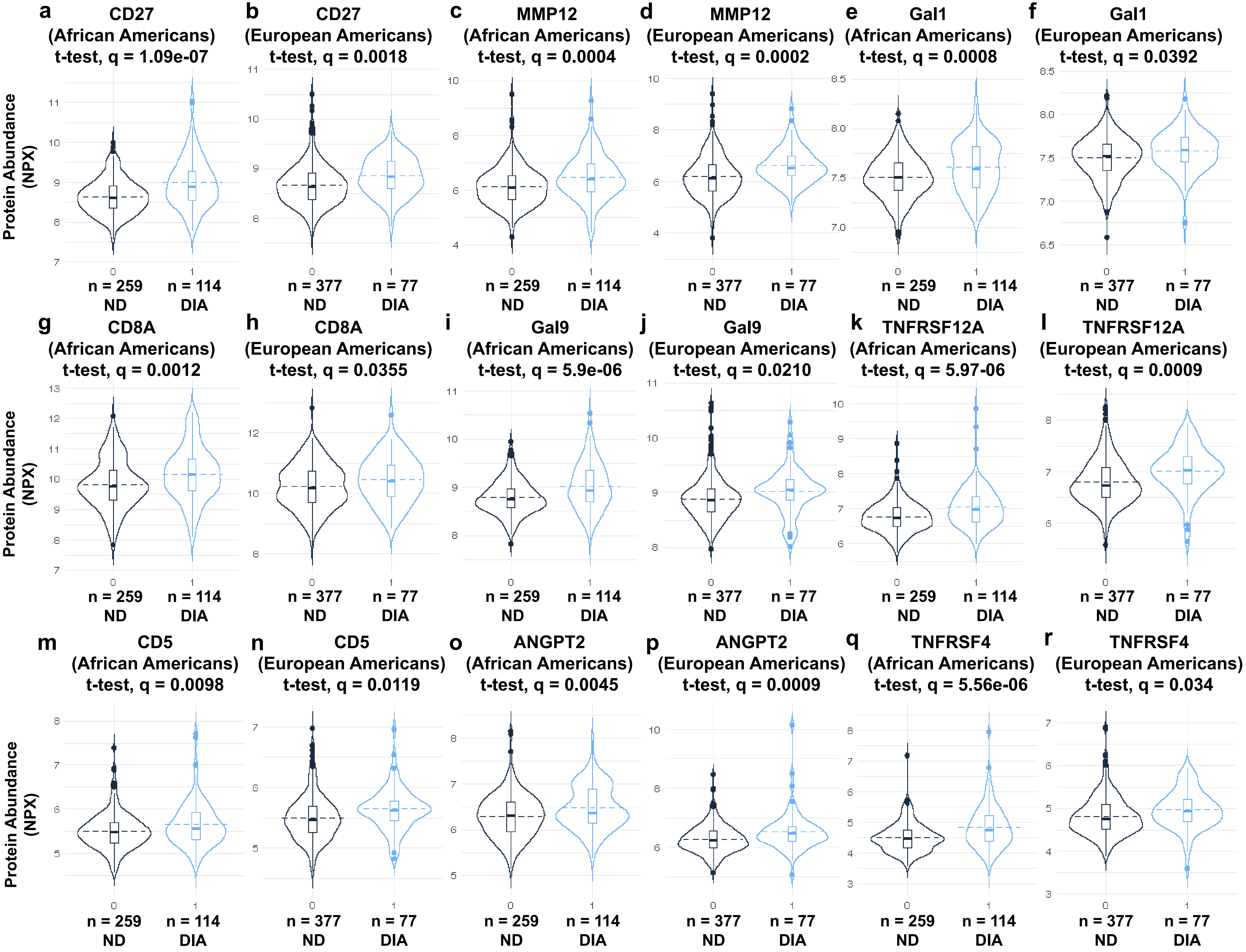


**Supplementary Figure 2.** Violin plots showing nine diabetes-associated proteins that are upregulated only in diabetic men of American men (AA and EA). A two-sided t-test was used to compare the levels of the proteins in diabetic vs. non-diabetic men. Significance was determined at $q < 0.05$.
