## Supplemental Tables for "Diabetes-Associated Immune Proteomic Signatures among Ghanaian, African American, and European American men"

**Supplementary Table 1.**
Demographic Characteristics of non-diabetic and diabetic study participants, stratified by self-reported race (*NCI-Ghana: N = 647, NCI-Maryland: N = 827)*

| | **Non-diabetic** | | | **Diabetic** | | |
|---|---|---|---|---|---|---|
| **Demographics** | **Af** (n=602) | **AA** (n=259) | **EA** (n=377) | **Af** (n=45) | **AA** (n=114 ) | **EA** (n=77) |
| Age[a] , mean (IQR[b]) in years | 59.819 (7.127) | 63.583 (7.985) | 66.894 (8.347) | 59.578 (6.811) | 66.544 (7.099) | 68.558 (7.732) |
| BMI, mean (SD[c]) in years | 24.247 (4.377) | 28.960 (4.783) | 27.041 (4.017) | 25.139 (4.403) | 31.193 (6.387) | 31.301 (5.923) |
| Education for NCI-MD & NCI-Ghana, *N (%)* | | | | | | |
| No formal education | 95 (15.8%) | 1 (0.4%) | 314 (83.3%) | 5 (11.1%) | 0 (0.0%) | 57 (74.0%) |
| Higher | 77 (12.8%) | 189 (73.0%) | 6 (1.6%) | 9 (20.0%) | 77 (67.5%) | 1 (1.3%) |
| Middle | 268 (44.5%) | 9 (3.5%) | 2 (0.5%) | 21 (46.7%) | 5 (4.4%) | 0 (0.0%) |
| Primary | 45 (7.5%) | 0 (0.0%) | 55 (14.6%) | 2 (4.4%) | 1 (0.9%) | 19 (24.7%) |
| Secondary | 117 (19.4%) | 60 (23.2%) | | 8 (17.8%) | 31 (27.2%) | |
| Smoking status, N (%) | | | | | | |
| never | 311 (54.0%) | 105 (40.9%) | 172 (46.0%) | 30 (69.8%) | 44 (38.6%) | 19 (25.3%) |
| former | 175 (30.4%) | 102 (39.7%) | 170 (45.5%) | 11 (25.6%) | 51 (44.7%) | 46 (61.3%) |
| current | 90 (15.6%) | 50 (19.5%) | 32 (8.6%) | 2 (4.7%) | 19 (16.7%) | 10 (13.3%) |
| Aspirin usage, N (%) | | | | | | |
| no | 527 (90.1%) | 151 (58.3%) | 153 (40.6%) | 36 (81.8%) | 27 (23.7%) | 20 (26.0%) |
| yes | 58 (9.9%) | 108 (41.7%) | 224 (59.4%) | 8 (18.2%) | 87 (76.3%) | 57 (74.0%) |

[a] Age at recruitment
[b]IQR: Interquartile range
[c]SD: Standard deviation

**Supplementary Table 2.**

Comparison of mean serum protein levels between non-diabetic and diabetic participants, stratified by self-reported race *(NCI-Ghana: N = 647, NCI-Maryland: N = 827)*

| | **Total population** **Mean (SD[a])** | | | | **Ghanaian** **Mean (SD[a])** | | | | **African American** **Mean (SD[a])** | | | | **European American** **Mean (SD[a])** | | | |
|---|---|---|---|---|---|---|---|---|---|---|---|---|---|---|---|---|
| **Results** | **non-diabetic (n=1,238)** | **diabetic (n=236)** | ***P* value*** | **q-value** | **non-diabetic (n=602)** | **diabetic (n=45)** | ***P* value*** | **q-value** | **non-diabetic (n=259)** | **diabetic (n=114)** | ***P* value*** | **q-value** | **non-diabetic (n=377)** | **diabetic (n=77)** | ***P* value*** | **q-value** |
| IL8 | 10.043 (2.491) | 9.472 (2.212) | **0.0010637** | **0.00256733** | 10.508 (2.025) | 10.276 (1.919) | 0.45826972 | 0.69589106 | 9.485 (2.785) | 9.215 (2.274) | 0.36458897 | 0.45994305 | 9.684 (2.802) | 9.383 (2.195) | 0.37567796 | 0.50500977 |
| TNFRSF9 | 6.556 (0.589) | 6.691 (0.685) | **0.00181234** | **0.00395551** | 6.665 (0.637) | 6.745 (0.661) | 0.41992472 | 0.69055195 | 6.298 (0.513) | 6.653 (0.793) | **3.95E-07** | **5.94E-06** | 6.560 (0.495) | 6.714 (0.506) | **0.01345658** | 0.05015634 |
| TIE2 | 8.735 (0.358) | 8.687 (0.315) | 0.05455638 | 0.07848462 | 8.870 (0.392) | 8.978 (0.330) | 0.07147052 | 0.27339337 | 8.595 (0.276) | 8.606 (0.281) | 0.71685509 | 0.79435295 | 8.617 (0.260) | 8.637 (0.251) | 0.52570075 | 0.67355415 |
| CD40L | 9.493 (0.743) | 9.414 (0.932) | 0.15303827 | 0.19306366 | 9.468 (0.695) | 9.652 (0.677) | 0.08679357 | 0.2965447 | 9.489 (0.768) | 9.377 (0.912) | 0.22275013 | 0.32044751 | 9.536 (0.797) | 9.330 (1.070) | 0.05314646 | 0.12105583 |
| CD244 | 6.949 (0.552) | 6.774 (0.463) | **5.13E-06** | **2.4614E-05** | 7.270 (0.525) | 7.262 (0.511) | 0.9203859 | 0.97769479 | 6.630 (0.378) | 6.646 (0.388) | 0.70609536 | 0.79435295 | 6.657 (0.378) | 6.680 (0.336) | 0.62908755 | 0.73693119 |
| EGF | 11.650 (0.857) | 11.440 (1.102) | **0.00106848** | **0.00256733** | 11.857 (0.698) | 11.943 (0.745) | 0.42904843 | 0.69055195 | 11.488 (0.987) | 11.376 (1.079) | 0.32882138 | 0.42130242 | 11.430 (0.913) | 11.241 (1.228) | 0.12148967 | 0.22641262 |
| ANG1 | 11.176 (0.299) | 11.156 (0.339) | 0.34236236 | 0.40105305 | 11.144 (0.320) | 11.240 (0.338) | 0.05381066 | 0.2595573 | 11.187 (0.282) | 11.138 (0.275) | 0.11784481 | 0.21007117 | 11.220 (0.271) | 11.133 (0.415) | **0.02051836** | 0.06008948 |
| IL7 | 6.452 (0.582) | 6.398 (0.589) | 0.1932792 | 0.23655066 | 6.377 (0.561) | 6.443 (0.616) | 0.44595545 | 0.69055195 | 6.400 (0.589) | 6.402 (0.551) | 0.97111721 | 0.9831063 | 6.610 (0.582) | 6.367 (0.633) | **0.0011147** | **0.00761712** |
| PGF | 8.880 (0.361) | 9.067 (0.541) | **3.51E-11** | **4.7929E-10** | 8.814 (0.346) | 8.982 (0.533) | **0.00280285** | **0.04601922** | 8.851 (0.363) | 9.099 (0.644) | **3.46E-06** | **3.16E-05** | 9.004 (0.352) | 9.070 (0.342) | 0.13167584 | 0.23994257 |
| IL6 | 4.507 (1.502) | 4.425 (1.067) | 0.42584045 | 0.47834133 | 4.845 (1.689) | 4.646 (1.258) | 0.44048197 | 0.69055195 | 4.202 (1.153) | 4.487 (1.125) | **0.02753039** | 0.06449977 | 4.176 (1.263) | 4.204 (0.798) | 0.85124024 | 0.91844337 |
| MCP1 | 11.724 (0.788) | 11.933 (0.741) | **0.00016269** | **0.0005131** | 11.255 (0.549) | 11.243 (0.402) | 0.88503772 | 0.97223275 | 11.799 (0.750) | 11.984 (0.802) | **0.03207113** | 0.07013592 | 12.420 (0.578) | 12.261 (0.504) | **0.02539224** | 0.06940546 |
| CRTAM | 5.770 (0.812) | 5.574 (0.697) | **0.00053209** | **0.00150453** | 6.261 (0.719) | 6.201 (0.672) | 0.5888697 | 0.77882767 | 5.250 (0.622) | 5.353 (0.619) | 0.14304779 | 0.24437333 | 5.343 (0.571) | 5.535 (0.602) | **0.00811852** | **0.03698437** |
| MCP4 | 10.334 (0.744) | 10.258 (0.677) | 0.14242718 | 0.18248482 | 10.379 (0.767) | 10.484 (0.599) | 0.36790555 | 0.65583163 | 10.457 (0.733) | 10.313 (0.700) | 0.07864153 | 0.14996757 | 10.179 (0.688) | 10.043 (0.631) | 0.11033285 | 0.21541166 |
| TRAIL | 8.587 (0.391) | 8.674 (0.408) | **0.00183304** | **0.00395551** | 8.491 (0.439) | 8.538 (0.500) | 0.49455091 | 0.72416383 | 8.713 (0.326) | 8.753 (0.398) | 0.30717532 | 0.40626411 | 8.653 (0.305) | 8.636 (0.336) | 0.6751779 | 0.76895261 |
| CXCL9 | 8.612 (1.079) | 8.494 (1.033) | 0.12106137 | 0.16011342 | 9.067 (1.050) | 9.073 (1.073) | 0.97165362 | 0.98364934 | 7.880 (0.887) | 8.296 (1.079) | **0.00011572** | **0.00059307** | 8.388 (0.883) | 8.449 (0.802) | 0.57705115 | 0.70866701 |
| CAIX | 5.407 (0.716) | 5.445 (0.749) | 0.45794625 | 0.50745395 | 5.610 (0.754) | 5.729 (0.800) | 0.31000159 | 0.63550326 | 5.159 (0.653) | 5.452 (0.792) | **0.0002241** | **0.0010209** | 5.252 (0.597) | 5.269 (0.592) | 0.82339253 | 0.91240791 |
| ADA | 3.799 (0.533) | 3.778 (0.609) | 0.59225171 | 0.64752854 | 3.903 (0.461) | 3.932 (0.418) | 0.68090267 | 0.82108851 | 3.707 (0.493) | 3.783 (0.650) | 0.21565382 | 0.31577878 | 3.696 (0.627) | 3.681 (0.628) | 0.84911131 | 0.91844337 |
| Gal9 | 8.896 (0.380) | 9.012 (0.453) | 0.00003627 | 0.00014163 | 8.946 (0.380) | 8.942 (0.397) | 0.95384858 | 0.97769479 | 8.794 (0.355) | 9.028 (0.498) | **4.35E-07** | **5.94E-06** | 8.888 (0.383) | 9.029 (0.414) | **0.00384586** | **0.02102403** |
| VEGFR2 | 7.738 (0.263) | 7.746 (0.258) | 0.69819164 | 0.75331203 | 7.725 (0.270) | 7.845 (0.220) | **0.00375076** | 0.05126039 | 7.759 (0.252) | 7.746 (0.239) | 0.64630908 | 0.75518131 | 7.747 (0.260) | 7.688 (0.291) | 0.07526795 | 0.1521334 |
| CD40 | 12.043 (0.428) | 12.106 (0.523) | **0.0478631** | 0.07135953 | 12.069 (0.393) | 12.211 (0.512) | **0.02338768** | 0.14752229 | 11.977 (0.461) | 12.084 (0.594) | 0.0593767 | 0.1187534 | 12.046 (0.454) | 12.076 (0.403) | 0.59863019 | 0.72187759 |
| IL18 | 9.836 (0.705) | 9.825 (0.676) | 0.82902769 | 0.84975338 | 9.937 (0.777) | 10.016 (0.703) | 0.50789943 | 0.73066234 | 9.546 (0.620) | 9.702 (0.708) | **0.03250201** | 0.07013592 | 9.874 (0.576) | 9.896 (0.576) | 0.76475332 | 0.85903795 |
| GZMH | 6.827 (1.526) | 6.174 (1.086) | **4.49E-10** | **5.2597E-09** | 7.846 (1.266) | 7.358 (0.973) | **0.01164144** | 0.10606645 | 5.976 (0.914) | 5.970 (0.940) | 0.95494985 | 0.9831063 | 5.785 (1.129) | 5.784 (0.859) | 0.99505491 | 0.9950549 |
| CXCL1 | 11.692 (0.840) | 11.539 (0.768) | **0.00935055** | **0.01738887** | 12.191 (0.488) | 12.051 (0.532) | 0.06606227 | 0.27085531 | 11.831 (0.684) | 11.843 (0.565) | 0.8693763 | 0.92582931 | 10.799 (0.638) | 10.789 (0.567) | 0.89387552 | 0.93971527 |
| TNFSF14 | 6.945 (0.842) | 6.929 (0.897) | 0.79252841 | 0.83317089 | 6.864 (0.771) | 6.925 (0.761) | 0.60913402 | 0.79284111 | 6.876 (0.875) | 6.865 (0.940) | 0.91667767 | 0.96368681 | 7.121 (0.901) | 7.025 (0.906) | 0.3933757 | 0.52027109 |
| TWEAK | 9.854 (0.354) | 9.780 (0.344) | **0.00298484** | **0.00611892** | 9.791 (0.353) | 9.817 (0.341) | 0.62790728 | 0.8045062 | 9.769 (0.319) | 9.727 (0.346) | 0.25999119 | 0.3613437 | 10.014 (0.326) | 9.835 (0.336) | **0.00001596** | **0.00026174** |
| PDGFB | 12.561 (0.124) | 12.540 (0.160) | **0.02033622** | **0.03403204** | 12.554 (0.131) | 12.573 (0.146) | 0.3404103 | 0.65013689 | 12.559 (0.122) | 12.531 (0.139) | 0.05616404 | 0.11513628 | 12.574 (0.114) | 12.532 (0.193) | **0.0100243** | **0.04109963** |
| PDCD1 | 3.845 (0.636) | 3.855 (0.727) | 0.81676742 | 0.8477839 | 3.967 (0.653) | 4.024 (0.534) | 0.57040673 | 0.77072358 | 3.642 (0.578) | 3.831 (0.880) | **0.01434268** | **0.03593481** | 3.788 (0.605) | 3.792 (0.543) | 0.95185164 | 0.98799786 |
| FASLG | 6.704 (0.474) | 6.589 (0.506) | **0.00073713** | **0.00194983** | 6.736 (0.520) | 6.620 (0.615) | 0.15479471 | 0.45978461 | 6.622 (0.432) | 6.579 (0.514) | 0.39892096 | 0.48823167 | 6.709 (0.415) | 6.586 (0.422) | **0.01820472** | 0.05741489 |
| MCP2 | 9.057 (0.686) | 8.897 (0.704) | **0.00109581** | **0.00256733** | 9.262 (0.614) | 9.294 (0.600) | 0.73683976 | 0.87566464 | 9.169 (0.646) | 9.095 (0.596) | 0.29877484 | 0.4016317 | 8.652 (0.647) | 8.371 (0.603) | **0.0004858** | **0.00362142** |
| CCL4 | 9.779 (1.105) | 9.414 (0.924) | **1.97E-06** | **1.3469E-05** | 10.277 (1.131) | 10.145 (0.943) | 0.44633236 | 0.69055195 | 9.347 (0.889) | 9.424 (0.841) | 0.43693393 | 0.52689088 | 9.281 (0.810) | 8.971 (0.746) | **0.002037** | **0.011931** |
| Gal1 | 7.522 (0.237) | 7.603 (0.242) | **2.20E-06** | **1.3896E-05** | 7.539 (0.240) | 7.624 (0.237) | **0.02174688** | 0.14752229 | 7.508 (0.219) | 7.606 (0.253) | **0.0001619** | **0.00078093** | 7.505 (0.243) | 7.584 (0.228) | **0.00908659** | **0.03921581** |
| PDL1 | 5.780 (0.531) | 5.877 (0.702) | **0.01494553** | **0.02607518** | 5.917 (0.521) | 6.223 (0.809) | **0.00030195** | **0.0247599** | 5.612 (0.536) | 5.838 (0.708) | **0.00078799** | **0.00323076** | 5.678 (0.487) | 5.734 (0.553) | 0.36918791 | 0.5045568 |
| CD27 | 8.842 (0.482) | 8.992 (0.540) | **0.000018** | **0.0000738** | 9.036 (0.462) | 9.231 (0.495) | **0.00657845** | 0.07706184 | 8.643 (0.436) | 8.985 (0.615) | **2.65E-09** | **1.09E-07** | 8.667 (0.417) | 8.862 (0.383) | **0.00017451** | **0.00176236** |
| HGF | 9.331 (0.472) | 9.514 (0.503) | **8.67E-08** | **7.6875E-07** | 9.219 (0.454) | 9.307 (0.394) | 0.20751822 | 0.51565133 | 9.361 (0.482) | 9.519 (0.487) | **0.00379453** | **0.01196736** | 9.489 (0.446) | 9.625 (0.550) | **0.01968551** | 0.05978562 |
| GZMA | 6.528 (0.626) | 6.408 (0.494) | **0.00563106** | **0.0107383** | 6.843 (0.602) | 6.758 (0.469) | 0.35678244 | 0.65013689 | 6.236 (0.444) | 6.342 (0.469) | **0.03677085** | 0.07731307 | 6.227 (0.518) | 6.302 (0.457) | 0.23261622 | 0.37401036 |
| HO1 | 12.421 (0.954) | 12.606 (0.742) | **0.00484606** | **0.00946136** | 11.939 (1.125) | 11.928 (1.252) | 0.94659636 | 0.97769479 | 12.781 (0.403) | 12.766 (0.419) | 0.74016272 | 0.80924455 | 12.942 (0.359) | 12.766 (0.447) | **0.00019343** | **0.00176236** |
| CX3CL1 | 7.099 (0.412) | 7.179 (0.538) | **0.00954267** | **0.01738887** | 7.163 (0.401) | 7.351 (0.470) | **0.00280605** | **0.04601922** | 7.012 (0.425) | 7.235 (0.630) | **0.00007426** | **0.00043495** | 7.055 (0.404) | 6.993 (0.346) | 0.21313322 | 0.34953845 |
| CD70 | 4.774 (0.495) | 4.697 (0.473) | **0.0279318** | **0.0440463** | 5.006 (0.415) | 5.057 (0.383) | 0.4210877 | 0.69055195 | 4.611 (0.443) | 4.676 (0.477) | 0.20206789 | 0.30684385 | 4.515 (0.474) | 4.517 (0.397) | 0.9711887 | 0.9950549 |
| TNFRSF12A | 6.774 (0.439) | 7.015 (0.523) | **1.33E-13** | **2.7286E-12** | 6.755 (0.430) | 6.882 (0.481) | 0.05798092 | 0.2641353 | 6.778 (0.444) | 7.061 (0.585) | **5.10E-07** | **5.97E-06** | 6.802 (0.450) | 7.025 (0.437) | **0.00007886** | **0.00092379** |
| CCL23 | 10.964 (0.553) | 11.052 (0.574) | **0.02570993** | **0.04133753** | 10.842 (0.542) | 10.960 (0.558) | 0.15914674 | 0.45978461 | 10.813 (0.522) | 10.989 (0.619) | **0.00483079** | **0.01414731** | 11.264 (0.468) | 11.200 (0.484) | 0.27975171 | 0.40963642 |
| CD5 | 5.671 (0.443) | 5.715 (0.467) | 0.1655669 | 0.20570433 | 5.846 (0.426) | 5.974 (0.441) | 0.05244272 | 0.2595573 | 5.508 (0.411) | 5.658 (0.513) | **0.00287363** | **0.00981824** | 5.502 (0.377) | 5.647 (0.350) | **0.00201707** | **0.011931** |
| CCL3 | 8.867 (1.927) | 8.527 (1.734) | **0.01170169** | **0.02085953** | 9.734 (1.976) | 9.645 (2.036) | 0.77140024 | 0.90364028 | 8.273 (1.754) | 8.622 (1.761) | 0.07742064 | 0.14996757 | 7.893 (1.212) | 7.733 (0.946) | 0.2774873 | 0.40963642 |
| MMP7 | 12.031 (0.302) | 12.208 (0.293) | **2.82E-16** | **1.1554E-14** | 12.071 (0.293) | 12.212 (0.310) | **0.00194792** | **0.04601922** | 12.037 (0.311) | 12.247 (0.294) | **2.46E-09** | **1.09E-07** | 11.965 (0.298) | 12.148 (0.277) | **9.32E-07** | **2.55E-05** |
| NCR1 | 3.556 (0.572) | 3.889 (0.683) | **4.19E-15** | **1.1455E-13** | 3.327 (0.510) | 3.603 (0.662) | **0.00066649** | **0.02732609** | 3.537 (0.501) | 3.884 (0.754) | **2.76E-07** | **5.65E-06** | 3.935 (0.509) | 4.064 (0.513) | **0.04383167** | 0.10571167 |
| DCN | 5.663 (0.286) | 5.755 (0.299) | **7.62E-06** | **3.2899E-05** | 5.634 (0.290) | 5.752 (0.300) | **0.0085216** | 0.0873464 | 5.673 (0.294) | 5.762 (0.322) | **0.00912147** | **0.02493202** | 5.703 (0.267) | 5.746 (0.263) | 0.2023636 | 0.34570448 |
| TNFRSF21 | 9.013 (0.272) | 9.121 (0.314) | **6.04E-08** | **6.1879E-07** | 8.954 (0.271) | 9.059 (0.340) | **0.01411905** | 0.11577621 | 8.991 (0.274) | 9.126 (0.339) | **0.00006042** | **0.00041287** | 9.125 (0.237) | 9.152 (0.254) | 0.36086887 | 0.50154661 |

| | | | | | | | | | | | | | | | | |
|---|---|---|---|---|---|---|---|---|---|---|---|---|---|---|---|---|
| TNFRSF4 | 4.581 (0.506) | 4.846 (0.604) | **1.74E-12** | **2.8536E-11** | 4.459 (0.502) | 4.625 (0.588) | **0.03435102** | 0.20119883 | 4.524 (0.477) | 4.849 (0.682) | **2.18E-07** | **5.65E-06** | 4.816 (0.451) | 4.969 (0.439) | **0.006561** | **0.03362513** |
| CCL17 | 10.477 (0.776) | 10.384 (0.813) | 0.09388393 | 0.13048275 | 10.582 (0.750) | 10.450 (0.625) | 0.24990825 | 0.59799545 | 10.578 (0.764) | 10.616 (0.740) | 0.65387646 | 0.75518131 | 10.240 (0.775) | 10.002 (0.879) | **0.01689637** | 0.05542009 |
| ANGPT2 | 6.286 (0.499) | 6.456 (0.555) | **2.56E-06** | **1.5001E-05** | 6.283 (0.529) | 6.276 (0.516) | 0.93781291 | 0.97769479 | 6.302 (0.473) | 6.476 (0.470) | **0.00115948** | **0.00452749** | 6.280 (0.468) | 6.533 (0.667) | **0.00007556** | **0.00092379** |
| LAMP3 | 5.755 (0.696) | 5.872 (0.799) | **0.02199854** | **0.03607761** | 5.695 (0.640) | 5.653 (0.664) | 0.66904998 | 0.81883729 | 5.661 (0.809) | 5.927 (0.921) | **0.00530032** | **0.01498711** | 5.916 (0.672) | 5.917 (0.650) | 0.99192326 | 0.9950549 |
| CASP8 | 6.512 (1.252) | 6.191 (1.225) | **0.00030952** | **0.00094002** | 6.933 (1.077) | 7.087 (1.026) | 0.35412316 | 0.65013689 | 5.963 (1.170) | 5.961 (1.141) | 0.98428546 | 0.9842855 | 6.216 (1.336) | 6.009 (1.225) | 0.21161898 | 0.34953845 |
| ICOSLG | 7.061 (0.833) | 6.837 (0.626) | **0.0000866** | **0.00030875** | 7.511 (0.977) | 7.596 (0.959) | 0.57334315 | 0.77072358 | 6.649 (0.267) | 6.705 (0.352) | 0.09671276 | 0.1785634 | 6.627 (0.279) | 6.589 (0.255) | 0.27050902 | 0.40963642 |
| MMP12 | 6.419 (0.783) | 6.576 (0.740) | **0.00440841** | **0.00881682** | 6.691 (0.729) | 6.801 (0.605) | 0.3263739 | 0.65013689 | 6.139 (0.698) | 6.472 (0.813) | **0.00006845** | **0.00043176** | 6.177 (0.776) | 6.600 (0.671) | **0.00001046** | **0.00021443** |
| CXCL13 | 9.372 (0.646) | 9.231 (0.504) | **0.00147159** | **0.00335196** | 9.538 (0.599) | 9.518 (0.457) | 0.82829671 | 0.94333792 | 9.226 (0.773) | 9.158 (0.524) | 0.39284112 | 0.48807531 | 9.209 (0.553) | 9.171 (0.442) | 0.56794014 | 0.70866701 |
| VEGFA | 9.811 (0.541) | 9.949 (0.605) | **0.00046133** | **0.00135104** | 9.779 (0.583) | 9.866 (0.752) | 0.34143919 | 0.65013689 | 9.800 (0.528) | 9.975 (0.585) | **0.00446778** | **0.01356881** | 9.871 (0.473) | 9.958 (0.539) | 0.15423009 | 0.27493192 |
| CCL20 | 6.960 (1.641) | 6.608 (1.382) | **0.00202493** | **0.00425755** | 8.048 (1.272) | 7.783 (0.973) | 0.17288167 | 0.45978461 | 6.126 (1.247) | 6.488 (1.446) | **0.01446157** | **0.03593481** | 5.796 (1.217) | 6.098 (1.071) | **0.04334597** | 0.10571167 |
| KLRD1 | 7.313 (1.099) | 6.959 (0.827) | **2.74E-06** | **1.5001E-05** | 8.042 (1.029) | 7.873 (0.916) | 0.28539443 | 0.61585114 | 6.602 (0.664) | 6.645 (0.677) | 0.56734101 | 0.67423133 | 6.638 (0.568) | 6.888 (0.547) | **0.00043225** | **0.00354445** |
| GZMB | 5.137 (1.139) | 4.713 (0.950) | **9.38E-08** | **7.6875E-07** | 5.593 (1.113) | 5.249 (1.000) | **0.04454728** | 0.24352513 | 4.583 (0.810) | 4.618 (0.913) | 0.71249734 | 0.79435295 | 4.788 (1.084) | 4.541 (0.869) | 0.05998856 | 0.13294762 |
| CD83 | 3.466 (0.385) | 3.598 (0.509) | **5.40E-06** | **2.4614E-05** | 3.501 (0.377) | 3.604 (0.395) | 0.07813455 | 0.27856666 | 3.355 (0.390) | 3.605 (0.622) | **3.39E-06** | **3.16E-05** | 3.486 (0.379) | 3.582 (0.365) | **0.04187868** | 0.10571167 |
| IL12 | 7.280 (0.737) | 7.559 (0.902) | **3.26E-07** | **2.4265E-06** | 7.157 (0.685) | 7.265 (0.729) | 0.30853533 | 0.63550326 | 7.153 (0.717) | 7.515 (1.003) | **0.00009038** | **0.00049408** | 7.565 (0.752) | 7.797 (0.774) | **0.01480634** | 0.05278782 |
| CSF1 | 8.896 (0.231) | 8.962 (0.281) | **0.00011187** | **0.00038222** | 8.921 (0.235) | 8.979 (0.277) | 0.11007379 | 0.36104203 | 8.833 (0.228) | 8.963 (0.310) | **8.69E-06** | **7.13E-05** | 8.900 (0.219) | 8.950 (0.236) | 0.07023716 | 0.14767813 |
| ARG1 | 5.367 (0.287) | 5.402 (0.365) | 0.10406265 | 0.14221896 | 5.313 (0.159) | 5.299 (0.088) | 0.55552282 | 0.77072358 | 5.349 (0.240) | 5.419 (0.369) | **0.02948046** | 0.06714994 | 5.466 (0.420) | 5.436 (0.444) | 0.57903281 | 0.70866701 |
| IL4 | 0.810 (0.778) | 0.802 (0.728) | 0.88263632 | 0.88263632 | 0.596 (0.315) | 0.627 (0.367) | 0.53142151 | 0.75132007 | 0.988 (1.058) | 0.857 (0.789) | 0.23781015 | 0.33621428 | 1.031 (0.960) | 0.823 (0.783) | 0.0760667 | 0.1521334 |
| IL5 | 2.743 (1.450) | 2.706 (1.581) | 0.7217728 | 0.76864116 | 2.891 (1.571) | 3.466 (2.232) | **0.02244744** | 0.14752229 | 2.521 (1.233) | 2.709 (1.568) | 0.21395905 | 0.31577878 | 2.659 (1.360) | 2.257 (0.799) | **0.01256084** | **0.04904709** |
| CD28 | 2.652 (0.370) | 2.656 (0.288) | 0.87875999 | 0.88263632 | 2.679 (0.375) | 2.688 (0.183) | 0.87429267 | 0.97223275 | 2.645 (0.360) | 2.656 (0.259) | 0.76763563 | 0.82823841 | 2.614 (0.367) | 2.638 (0.369) | 0.60748888 | 0.72194333 |
| FGF2 | 1.762 (0.651) | 1.666 (0.599) | **0.03573869** | 0.05529382 | 1.828 (0.649) | 1.968 (0.750) | 0.16705289 | 0.45978461 | 1.634 (0.596) | 1.552 (0.491) | 0.19760789 | 0.30573298 | 1.744 (0.677) | 1.657 (0.594) | 0.2994337 | 0.43076427 |
| NOS3 | 1.466 (0.442) | 1.527 (0.410) | 0.05173646 | 0.07575696 | 1.605 (0.462) | 1.739 (0.468) | 0.06137943 | 0.2649007 | 1.391 (0.445) | 1.458 (0.383) | 0.16315189 | 0.26232266 | 1.296 (0.318) | 1.504 (0.375) | **6.34E-07** | **2.55E-05** |
| ADGRG1 | 2.328 (0.937) | 2.995 (1.182) | **4.13E-21** | **3.3841E-19** | 2.293 (0.936) | 2.458 (0.973) | 0.25524196 | 0.59799545 | 2.408 (1.056) | 2.920 (1.113) | **0.00002785** | **0.00020761** | 2.330 (0.848) | 3.420 (1.252) | **2.90E-19** | **2.38E-17** |
| MICAB | 4.646 (1.727) | 4.829 (1.783) | 0.13809271 | 0.17973972 | 4.560 (1.788) | 5.051 (1.535) | 0.07334944 | 0.27339337 | 4.516 (1.772) | 4.804 (1.786) | 0.15081732 | 0.24911124 | 4.871 (1.575) | 4.735 (1.919) | 0.50767413 | 0.66078216 |
| CD4 | 1.806 (0.463) | 1.838 (0.435) | 0.3246557 | 0.38582272 | 1.928 (0.523) | 1.966 (0.561) | 0.64039734 | 0.80752664 | 1.677 (0.399) | 1.819 (0.459) | **0.00273518** | **0.00975151** | 1.702 (0.334) | 1.794 (0.276) | **0.02416212** | 0.06832048 |
| IL10 | 4.467 (0.963) | 4.212 (0.727) | **0.00011691** | **0.00038346** | 4.982 (1.044) | 4.763 (0.948) | 0.17382101 | 0.45978461 | 3.975 (0.507) | 4.156 (0.628) | **0.00341274** | **0.01119379** | 3.982 (0.550) | 3.972 (0.534) | 0.88291844 | 0.93971527 |
| CD8A | 9.915 (0.909) | 10.212 (0.908) | **4.41E-06** | **2.2596E-05** | 9.754 (1.001) | 9.862 (1.067) | 0.48685463 | 0.72416383 | 9.830 (0.800) | 10.171 (0.872) | **0.00026664** | **0.00115076** | 10.230 (0.731) | 10.479 (0.781) | **0.00735232** | **0.03546413** |
| CCL19 | 10.244 (0.905) | 10.501 (0.879) | **0.00006303** | **0.00023493** | 10.147 (0.917) | 10.301 (0.723) | 0.27119548 | 0.60102782 | 10.468 (0.975) | 10.619 (0.993) | 0.17292322 | 0.27268658 | 10.246 (0.806) | 10.444 (0.754) | **0.0477958** | 0.11197873 |
| CXCL10 | 8.776 (0.908) | 8.552 (0.985) | **0.0006336** | **0.00173184** | 9.052 (0.862) | 8.867 (0.694) | 0.15902196 | 0.45978461 | 8.410 (0.924) | 8.533 (1.134) | 0.27223323 | 0.37205204 | 8.587 (0.829) | 8.398 (0.851) | 0.07020958 | 0.14767813 |
| PTN | 2.661 (1.082) | 2.729 (1.171) | 0.38226248 | 0.44076842 | 2.619 (0.863) | 2.772 (1.181) | 0.26403192 | 0.60102782 | 2.180 (1.157) | 2.387 (1.001) | 0.09799211 | 0.1785634 | 3.058 (1.193) | 3.209 (1.238) | 0.31506076 | 0.44543079 |
| IL12RB1 | 2.774 (0.473) | 2.814 (0.512) | 0.24097007 | 0.29058156 | 2.897 (0.510) | 2.908 (0.542) | 0.88923727 | 0.97223275 | 2.636 (0.424) | 2.799 (0.534) | **0.00180415** | **0.00672456** | 2.672 (0.387) | 2.781 (0.457) | **0.02991056** | 0.07911826 |
| VEGFC | 3.825 (0.496) | 3.707 (0.534) | **0.00088789** | **0.00227522** | 3.865 (0.538) | 3.865 (0.606) | 0.99162523 | 0.99162523 | 3.832 (0.439) | 3.708 (0.444) | **0.01272326** | **0.03365507** | 3.757 (0.455) | 3.612 (0.593) | **0.01675238** | 0.05542009 |
| MCP3 | 4.551 (2.171) | 4.312 (1.851) | 0.11338611 | 0.15242067 | 4.429 (1.719) | 4.457 (1.278) | 0.91559451 | 0.97769479 | 4.613 (2.536) | 4.227 (2.022) | 0.15189705 | 0.24911124 | 4.701 (2.515) | 4.352 (1.882) | 0.24889113 | 0.39248212 |
| CXCL5 | 13.646 (0.908) | 13.533 (0.957) | 0.08287808 | 0.11717246 | 14.186 (0.343) | 14.199 (0.273) | 0.80599361 | 0.93086586 | 13.954 (0.522) | 13.952 (0.550) | 0.9691219 | 0.9831063 | 12.573 (0.806) | 12.525 (0.886) | 0.63892304 | 0.73791107 |
| CXCL11 | 8.782 (1.324) | 8.560 (1.326) | **0.01851688** | **0.031633** | 9.456 (1.179) | 9.602 (1.368) | 0.42913752 | 0.69055195 | 8.588 (1.205) | 8.722 (1.246) | 0.32595578 | 0.42130242 | 7.840 (0.951) | 7.712 (0.798) | 0.27094365 | 0.40963642 |
| PDL2 | 3.858 (0.899) | 3.731 (0.679) | **0.03877867** | 0.05888613 | 4.303 (1.050) | 4.508 (0.992) | 0.20670613 | 0.51565133 | 3.497 (0.439) | 3.608 (0.436) | **0.02569197** | 0.06196299 | 3.395 (0.376) | 3.459 (0.343) | 0.1684512 | 0.29389358 |
| LAPTGFbeta1 | 3.164 (0.376) | 3.187 (0.373) | 0.38701617 | 0.44076842 | 3.141 (0.415) | 3.170 (0.470) | 0.64996047 | 0.80752664 | 3.192 (0.323) | 3.244 (0.288) | 0.14116518 | 0.24437333 | 3.181 (0.341) | 3.111 (0.409) | 0.11655506 | 0.22226787 |

*Unpaired student t-test for significance testing; q-value or false discovery rate for multiple testing

[a] SD: Standard deviation

**Supplementary Table 3.**

Association of African ancestry specific serum proteins (PGF, CX3CL1, PDL1, and NCR1) with odds of diabetes case status

| | Ghanaian | | | | African American | | | |
|---|---|---|---|---|---|---|---|---|
| | Non-diabetic<br>N | Diabetic<br>N | Univariable[a]<br>OR (95% CI) | Multivariable[b]<br>OR (95% CI) | Non-diabetic<br>N | Diabetic<br>N | Univariable[a]<br>OR (95% CI) | Multivariable[b]<br>OR (95% CI) |
| **PGF** | | | | | | | | |
| Low | 257 | 17 | Ref. | Ref. | 104 | 28 | Ref. | Ref. |
| Intermediate | 205 | 8 | 0.59 (0.25, 1.39) | 0.63 (0.26, 1.52) | 85 | 28 | 1.22 (0.67, 2.22) | 1.05 (0.56, 1.95) |
| High | 140 | 20 | 2.16 (1.10, 4.26) | 2.48 (1.21, 5.09) | 70 | 58 | 3.08 (1.79, 5.30) | 2.34 (1.28, 4.26) |
| $P_{trend}$ | | | 0.0053 | 0.0098 | | | 0 | 0 |
| **CX3CL1** | | | | | | | | |
| Low | 169 | 5 | Ref. | Ref. | 112 | 36 | Ref. | Ref. |
| Intermediate | 197 | 19 | 3.26 (1.19, 8.92) | 3.15 (1.14, 8.67) | 83 | 29 | 1.08 (0.62, 1.91) | 0.93 (0.51, 1.69) |
| High | 236 | 21 | 3.01 (1.11, 8.14) | 3.26 (1.19, 8.89) | 64 | 49 | 2.38 (1.40, 4.04) | 2.09 (1.18, 3.70) |
| $P_{trend}$ | | | 0.0263 | 0.0601 | | | 0.0022 | 0 |
| **PDL1** | | | | | | | | |
| Low | 123 | 7 | Ref. | Ref. | 132 | 41 | Ref. | Ref. |
| Intermediate | 200 | 10 | 0.88 (0.33, 2.36) | 1.07 (0.38, 3.04) | 87 | 32 | 1.18 (0.69, 2.02) | 0.96 (0.55, 1.70) |
| High | 279 | 28 | 1.76 (0.75, 4.15) | 2.20 (0.88, 5.48) | 40 | 41 | 3.3 (1.89, 5.77) | 3.04 (1.70, 5.46) |
| $P_{trend}$ | | | 0.1155 | 0.1323 | | | 0.0001 | 0 |
| **NCR1** | | | | | | | | |
| Low | 318 | 21 | Ref. | Ref. | 82 | 25 | Ref. | Ref. |
| Intermediate | 198 | 11 | 0.84 (0.40, 1.78) | 0.92 (0.43, 1.96) | 113 | 34 | 0.99 (0.55, 1.78) | 0.81 (0.44, 1.49) |
| High | 86 | 13 | 2.29 (1.10, 4.76) | 2.51 (1.19, 5.27) | 64 | 55 | 2.82 (1.56, 5.01) | 2.14 (1.17, 3.92) |
| $P_{trend}$ | | | 0.0491 | 0.0865 | | | 0.0001 | 0 |

[a]Un-adjusted logistic regression analysis

[b]Logistic regression adjusted for age and BMI at recruitment.

$P_{trend} \leq 0.05$ indicate significant associations in the multivariable logistic regression analysis

**Supplementary Table 4.**

Association of American specific serum proteins (ADGRG1, CD27, MMP12, GAL9, CD8A, GAL1, TNFRSF12a, ANGPT2, CD5, and TNFRSF4) with odds of diabetes case status

| | African American | | | | European American | | | |
|---|---|---|---|---|---|---|---|---|
| | Non-diabetic N | Diabetic N | Univariable[a] OR (95% CI) | Multivariable[b] OR (95% CI) | Non-diabetic N | Diabetic N | Univariable[a] OR (95% CI) | Multivariable[b] OR (95% CI) |
| **ADGRG1** | | | | | | | | |
| Low | 104 | 16 | Ref. | Ref. | 127 | 8 | Ref. | Ref. |
| Intermediate | 75 | 36 | 3.12 (1.61, 6.03) | 2.94 (1.50, 5.76) | 136 | 14 | 1.63 (0.66, 4.03) | 1.77 (0.69, 4.52) |
| High | 80 | 62 | 5.04 (2.70, 9.38) | 3.44 (1.78, 6.64) | 114 | 55 | 7.66 (3.50, 16.77) | 5.16 (2.16, 12.32) |
| $P_{trend}$ | | | 0 | 0 | | | 0 | 0 |
| **CD27** | | | | | | | | |
| Low | 137 | 36 | Ref. | Ref. | 189 | 21 | Ref. | Ref. |
| Intermediate | 78 | 29 | 1.22 (0.67, 2.22) | 1.32 (0.74, 2.35) | 133 | 31 | 2.10 (1.16, 3.81) | 1.62 (0.84, 3.11) |
| High | 44 | 49 | 41 (0.81, 2.48) | 3.39 (1.91, 6.01) | 55 | 25 | 4.09 (2.13, 7.86) | 3.43 (1.58, 7.45) |
| $P_{trend}$ | | | 0 | 0 | | | 0.0001 | 0 |
| **MMP12** | | | | | | | | |
| Low | 129 | 35 | Ref. | Ref. | 187 | 18 | Ref. | Ref. |
| Intermediate | 89 | 38 | 1.57 (0.92, 2.68) | 1.39 (0.80, 2.43) | 104 | 32 | 3.20 (1.71, 5.97) | 3.20 (1.60, 6.40) |
| High | 41 | 41 | 3.69 (2.08, 6.53) | 3.03 (1.65, 5.57) | 86 | 27 | 3.26 (1.70, 6.24) | 2.80 (1.32, 5.93) |
| $P_{trend}$ | | | 0 | 0 | | | 0.0001 | 0 |
| **GAL9** | | | | | | | | |
| Low | 123 | 32 | Ref. | Ref. | 132 | 15 | Ref. | Ref. |
| Intermediate | 79 | 31 | 1.51 (0.85, 2.66) | 1.30 (0.72, 2.34) | 143 | 20 | 1.23 (0.61, 2.50) | 1.05 (0.50, 2.20) |
| High | 57 | 51 | 3.44 (2.0, 5.91) | 2.62 (1.48, 4.63) | 102 | 42 | 3.62 (1.90, 6.90) | 2.39 (1.18, 4.84) |
| $P_{trend}$ | | | 0 | 0 | | | 0 | 0 |
| **CD8A** | | | | | | | | |
| Low | 100 | 29 | Ref. | Ref. | 75 | 11 | Ref. | Ref. |
| Intermediate | 98 | 39 | 1.37 (0.79, 2.39) | 1.31 (0.73, 2.34) | 133 | 23 | 1.18 (0.54, 2.55) | 1.16 (0.50, 2.68) |
| High | 61 | 46 | 2.60 (1.48, 4.57) | 2.51 (1.40, 4.52) | 169 | 43 | 1.73 (0.85, 3.55) | 1.39 (0.64, 3.01) |
| $P_{trend}$ | | | 0.0027 | 0 | | | 0.1931 | 0 |
| **GAL1** | | | | | | | | |
| Low | 102 | 33 | Ref. | Ref. | 144 | 18 | Ref. | Ref. |
| Intermediate | 82 | 28 | 1.06 (0.59, 1.89) | 0.74 (0.40, 1.38) | 121 | 26 | 1.72 (0.90, 3.29) | 1.33 (0.66, 2.69) |
| High | 75 | 53 | 2.18 (1.29, 3.70) | 1.37 (0.77, 2.44) | 112 | 33 | 2.36 (1.26, 4.40) | 1.67 (0.84, 3.33) |
| $P_{trend}$ | | | 0.005 | 0 | | | 0.0221 | 0 |
| **TNFRSF12a** | | | | | | | | |
| Low | 94 | 25 | Ref. | Ref. | 136 | 11 | Ref. | Ref. |
| Intermediate | 84 | 28 | 1.25 (0.68, 2.32) | 1.12 (0.59, 2.12) | 121 | 17 | 1.74 (0.78, 3.85) | 1.66 (0.72, 3.84) |
| High | 81 | 61 | 2.83 (1.63, 4.92) | 2.24 (1.25, 4.02) | 120 | 49 | 5.05 (2.51, 10.15) | 4.11 (1.91, 8.85) |
| $P_{trend}$ | | | 0.0002 | 0 | | | 0 | 0 |
| **ANGPT2** | | | | | | | | |
| Low | 85 | 24 | Ref. | Ref. | 137 | 13 | Ref. | Ref. |
| Intermediate | 83 | 44 | 1.88 (1.05, 3.36) | 1.49 (0.81, 2.73) | 131 | 29 | 2.33 (1.16, 4.68) | 1.76 (0.84, 3.68) |
| High | 91 | 46 | 1.79 (1.01, 3.18) | 1.53 (0.84, 2.79) | 109 | 35 | 3.38 (1.71, 6.71) | 2.19 (1.03, 4.64) |
| $P_{trend}$ | | | 0.0627 | 0 | | | 0.001 | 0 |
| **CD5** | | | | | | | | |
| Low | 127 | 41 | Ref. | Ref. | 188 | 20 | Ref. | Ref. |
| Intermediate | 86 | 40 | 1.44 (0.86, 2.41) | 1.34 (0.80, 2.32) | 127 | 39 | 2.89 (1.61, 5.18) | 2.42 (1.29, 4.55) |
| High | 46 | 33 | 2.22 (1.26, 3.93) | 2.07 (1.14, 3.75) | 62 | 18 | 2.73 (1.36, 5.49) | 2.14 (1.00, 4.61) |
| $P_{trend}$ | | | 0.0219 | 0 | | | 0.0005 | 0 |
| **TNFRSF4** | | | | | | | | |
| Low | 97 | 27 | Ref. | Ref. | 51 | 5 | Ref. | Ref. |
| Intermediate | 101 | 31 | 1.10 (0.61, 1.98) | 0.90 (0.49, 1.66) | 148 | 19 | 1.31 (0.47, 3.69) | 1.04 (0.35) |
| High | 61 | 56 | 3.30 (1.88, 5.77) | 2.61 (1.45, 4.71) | 178 | 53 | 3.04 (1.15, 8.00) | 1.95 (0.70, 5.41) |
| $P_{trend}$ | | | 0 | 0 | | | 0.0019 | 0 |

[a]Un-adjusted logistic regression analysis

[b]Logistic regression adjusted for age and BMI at recruitment.

$P_{trend} \leq 0.05$ indicate significant associations in the multivariable logistic regression analysis
